# Antibody language models enable sequence-guided prioritization of antibody candidates from B-cell repertoires

**DOI:** 10.64898/2026.12.24.776692

**Authors:** Diana Hinojosa-Trujillo, Martin Loza, Maritza Cordero-Ortiz, Eduardo Valdéz-Hernández, Daron M Standley, Kenta Nakai, Jesús Hernández

## Abstract

High-throughput B-cell receptor sequencing enables the identification of thousands of paired antibody sequences, translating these repertoires into experimentally validated antibody candidates remains a major challenge. Here, we developed an antibody language model-based framework to prioritize candidate antibodies from large-scale B-cell repertoires. Using a dataset of 6,907 paired antibody sequences from 377 publications, annotated according to experimentally reported neutralization of ancestral SARS-CoV-2, we fine-tuned AntiBERTy-based models using either VH+VL sequences or concatenated complementarity-determining regions (CDRs). The CDR-based AntiBERTy-CNN achieved the highest precision (0.763) and Matthews correlation coefficient (0.425), whereas the VH+VL model achieved the highest recall (0.870), F1 score (0.786), and ROC-AUC (0.789). We applied it to an independent repertoire of 22,784 antibody sequences obtained from individuals infected with ancestral SARS-CoV-2 and prioritized 23 candidates for experimental characterization. Among 19 antibodies evaluated, 14 exhibited EC₅₀ values below 5 µg/mL against ancestral RBD, while two retained detectable binding to Omicron BA.2 and two showed low binding to the JN.1 variant. These cross-reactive antibodies were identified without incorporating variant-specific binding information into model training. Our findings establish a sequence-based framework for prioritizing antibody candidates from large-scale B-cell repertoires and demonstrate its potential to recover antibodies recognizing antigenic features conserved across viral variants.

## Introduction

Advances in high-throughput and next-generation sequencing have greatly expanded access to naturally occurring antibody diversity. Single-cell BCR sequencing can now recover thousands to millions of paired heavy- and light-chain variable-region sequences, enabling the identification of antibodies with potential biological or therapeutic relevance (1, 2). However, antibody discovery still requires producing and experimentally characterizing candidate antibodies, creating a growing gap between the number of antibody sequences that can be identified and the number that can be functionally characterized (3). Computational approaches could bridge this gap by prioritizing candidates based on sequence information(4).

Predicting antibody function directly from sequence has become an important goal in computational antibody discovery (5). Neutralization is a key function of antiviral antibodies, as neutralizing antibodies can interfere with essential steps of viral infection and represent important candidates for therapeutic and prophylactic development (6, 7). Although antibody function ultimately depends on molecular interactions with the antigen and is strongly influenced by three-dimensional structure, antibody sequences encode features associated with antigen recognition and binding. These include the composition and configuration of the complementarity-determining regions (CDRs), germline gene usage, somatic mutations, sequence motifs, and heavy- and light-chain pairing (8–10). Among these features, the CDRs form a major component of the antigen-binding site, with CDRH3 displaying particularly high sequence and structural diversity (11). The functional relevance of sequence-derived features is also reflected in convergent antibody responses across different viral infections, in which antibodies from different individuals share sequence features associated with recognition of similar epitopes (10, 12).

Traditional machine learning approaches to predicting antibody neutralization have relied on engineered representations derived from antibody and antigen sequences, including sequence composition, similarity-based features, structural descriptors, and physicochemical information (13–15). Although informative, these representations depend on predefined features and may not fully capture complex or context-dependent relationships within antibody sequences. More recent deep learning approaches address this limitation by learning task-relevant representations directly from sequence data (4, 16). However, these models often require substantial labeled data to learn useful representations for a specific task.

Pretrained protein language models (PLMs) offer an alternative approach to addressing this issue. Trained on large collections of unlabeled protein sequences, they learn representations that capture general biological information about proteins and can be transferred to downstream prediction tasks (17, 18). While general PLMs such as ESM and ProteinBERT are trained across diverse protein families, they are not ideal for antibody studies because antibodies have distinctive sequence characteristics arising from V(D)J recombination, somatic hypermutation, and the high variability of their antigen-binding regions (17, 19). This has motivated the development of antibody-specific language models, including AntiBERTy, AntiBERTa, and AbLang (20–22). These models generate embeddings that capture antibody-specific sequence patterns and can be adapted to downstream tasks such as paratope prediction, identification of binding-related residues, and sequence recovery.

Despite these advances, predicting specific antibody functions, such as neutralization, remains challenging because experimentally characterized datasets are often limited. The COVID-19 pandemic offers an unusual opportunity: thousands of monoclonal antibodies were reported with sequence information and experimental characterization, including neutralization activity against SARS-CoV-2 and its variants (23, 24). This combination provides a valuable dataset for investigating sequence–function relationships and for testing whether antibody-specific language models can support neutralization prediction. Here, we show that antibody-specific language model representations can support the prediction of SARS-CoV-2 neutralization and the prioritization of candidate antibodies for experimental characterization. Using AntiBERTy-derived embeddings, we developed and evaluated predictive models based on paired heavy- and light-chain variable-region sequences and concatenated CDRs. We subsequently applied this framework to an independent repertoire of experimentally uncharacterized antibodies to identify candidates for further evaluation. This approach aimed to assess the utility of sequence-based prediction as a computational screening step between high-throughput antibody sequencing and experimental characterization.

## Results

We collected paired anti-SARS-CoV-2 antibody sequences and WT neutralization measurements (see Methods). After curation, antibodies were labeled as neutralizing or not neutralizing (binary label = 1 or 0, respectively), and paired VH+VL or concatenated CDR sequences were used to train AntiBERTy-CNN models and embedding-based conventional classifiers (Figure 1). We first evaluated these models on a held-out test set and then applied the complete trained pipeline to prioritize antibodies from an unlabeled private repertoire for experimental characterization.

**Figure 1.**
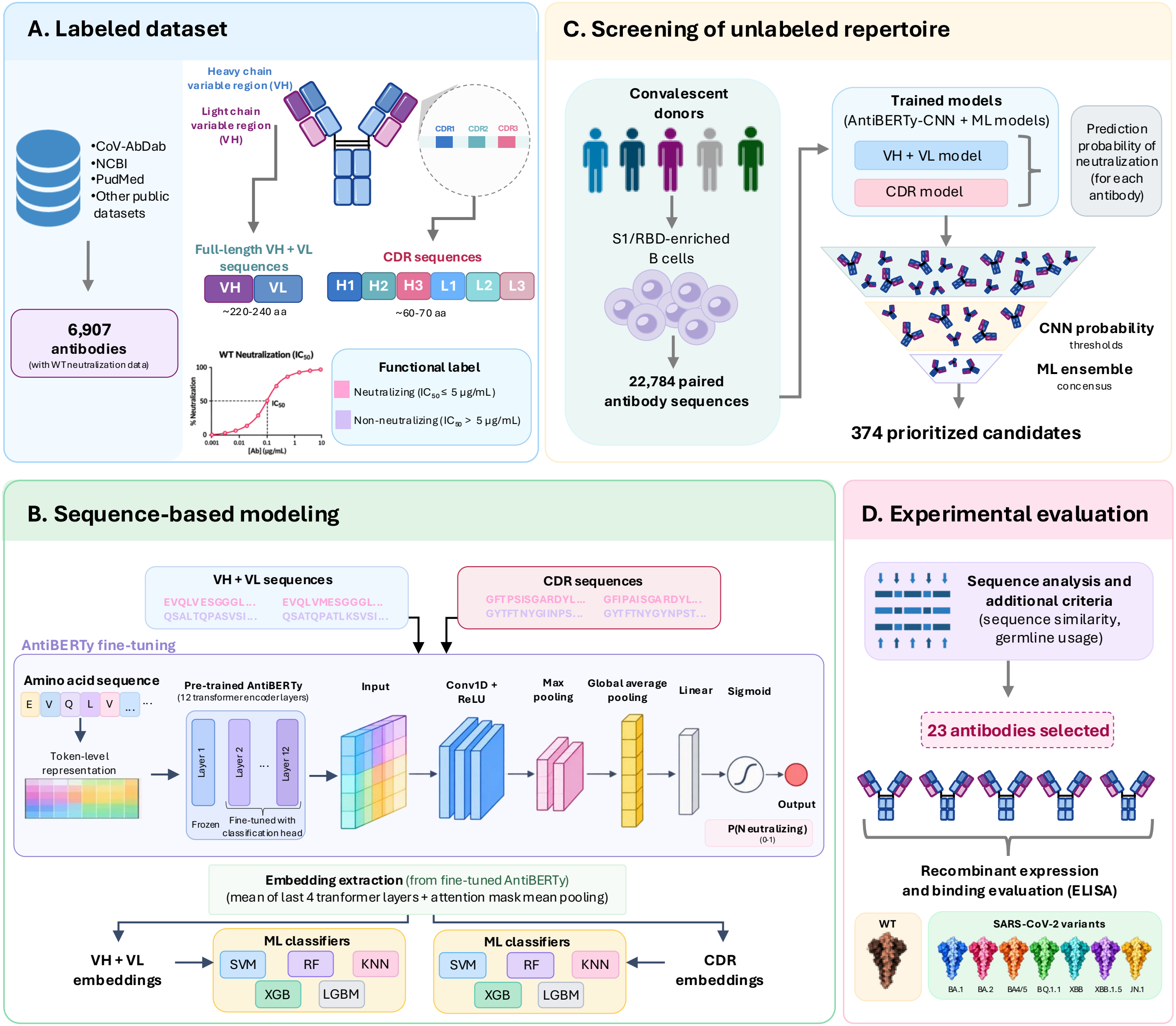
Overview of the computational workflow for antibody neutralization prediction and candidate prioritization. (A) A labeled reference dataset of 6,907 antibodies with experimentally measured WT SARS-CoV-2 neutralization was represented using either complete paired VH+VL sequences or concatenated CDR sequences. (B) Both sequence representations were used to fine-tune AntiBERTy with a convolutional classification head. Embeddings from the fine-tuned models were also used to train conventional machine-learning classifiers. (C) The trained models were applied to an independent unlabeled repertoire of 22,784 paired antibody sequences from SARS-CoV-2 convalescent donors. Predictions from the AntiBERTy-CNN models and conventional classifiers were combined to prioritize 374 candidate antibodies. (D) The prioritized candidates were further refined using sequence- and biology-based criteria, resulting in 23 antibodies selected for recombinant expression and experimental binding evaluation against WT and SARS-CoV-2 variants.

### Amino acid sequences predict WT antibody neutralization

The labeled reference dataset comprised 6,907 paired antibody sequences with experimentally measured neutralization activity against wild-type SARS-CoV-2 (Figure 1A). Of these, 4,069 antibodies were classified as neutralizing (58.9%) and 2,838 as non-neutralizing (41.1%). Germline gene analysis revealed diverse heavy- and light-chain gene usage, with IGHV1-69, IGHV3-30, and IGHV3-53 among the most frequently represented heavy-chain V genes (Supplementary Figure 1A–E). Several heavy- and light-chain V genes showed significant associations with neutralization, with some enriched among neutralizing antibodies and others among non-neutralizing antibodies (Fisher’s exact test, FDR < 0.05; Supplementary Figure 1F–G). Nevertheless, individual germline genes were represented in both classes. We split the dataset into training (n = 5,526), validation (n = 691), and test (n = 690) sets, preserving a similar class distribution across subsets.

We evaluated two fine-tuned AntiBERTy-CNN models and five conventional classifiers on the test set (Figures 1B). The models used either the complete paired VH+VL variable-region sequences or the six concatenated CDR sequences as input. Thus, every prediction was generated directly from antibody amino acid sequences without structural information of the epitope or paratope.

The CDR-based AntiBERTy-CNN achieved the highest precision (0.763) and MCC (0.425), whereas the VH+VL model achieved the highest recall (0.870), F1 score (0.786), and ROC-AUC (0.790) (Table 1). These results suggest that the two representations capture distinct inherent features; the CDR model produced fewer false-positive predictions among antibodies classified as neutralizing, while the VH+VL model recovered a larger proportion of experimentally identified neutralizers. Given these complementary prediction profiles, we retained both fine-tuned models to predict neutralizing antibodies for subsequent candidate prioritization.

**Table 1.** Performance of AntiBERTy-CNN and conventional machine-learning models on the test set. Performance metrics are shown for the CDR- and VH+VL-based AntiBERTy-CNN models and five conventional classifiers trained using each sequence representation. Accuracy, precision, recall, F1-score, Matthews correlation coefficient (MCC), and area under the receiver operating characteristic curve (ROC-AUC) were calculated on the independent test set (n = 690). The corresponding confusion matrix counts are reported as true positives (TP), false positives (FP), false negatives (FN), and true negatives (TN). Bold values indicate the best performance obtained for each metric across all evaluated models.

|  | **Performance metrics** |  |  |  |  |  | **Confusion matrix** |  |  |  |
| **Model** | **Accuracy** | **Precision** | **Recall** | **F1-score** | **MCC** | **ROC-AUC** | **TP** | **FP** | **FN** | **TN** |
|---|---|---|---|---|---|---|---|---|---|---|
| **AntiBERTy-CNN** |  |  |  |  |  |  |  |  |  |  |
| **AntiBERTy-CNN (CDR)** | **0.723** | **0.763** | 0.773 | 0.768 | **0.425** | 0.766 | 316 | 98 | 93 | 183 |
| **AntiBERTy-CNN (VH+VL)** | 0.719 | 0.716 | **0.870** | **0.786** | 0.404 | **0.790** | 356 | 141 | 53 | 140 |
| **Conventional classifiers — CDR** |  |  |  |  |  |  |  |  |  |  |
| SVM (CDR) | 0.712 | 0.735 | 0.802 | 0.767 | 0.393 | 0.750 | 328 | 118 | 81 | 163 |
| Random Forest (CDR) | 0.709 | 0.729 | 0.809 | 0.767 | 0.385 | 0.763 | 331 | 123 | 78 | 158 |
| XGBoost (CDR) | 0.707 | 0.727 | 0.809 | 0.766 | 0.382 | 0.769 | 331 | 124 | 78 | 157 |
| LightGBM (CDR) | 0.713 | 0.744 | 0.787 | 0.765 | 0.399 | 0.754 | 322 | 111 | 87 | 170 |
| KNN (CDR) | 0.706 | 0.741 | 0.775 | 0.757 | 0.385 | 0.739 | 317 | 111 | 92 | 170 |
| **Conventional classifiers — VH+VL** |  |  |  |  |  |  |  |  |  |  |
| SVM (VH+VL) | 0.678 | 0.713 | 0.765 | 0.738 | 0.324 | 0.726 | 313 | 126 | 96 | 155 |
| Random Forest (VH+VL) | 0.699 | 0.729 | 0.782 | 0.755 | 0.367 | 0.770 | 320 | 119 | 89 | 162 |
| XGBoost (VH+VL) | 0.693 | 0.726 | 0.773 | 0.749 | 0.355 | 0.772 | 316 | 119 | 93 | 162 |
| LightGBM (VH+VL) | 0.696 | 0.737 | 0.756 | 0.746 | 0.366 | 0.772 | 309 | 110 | 100 | 171 |
| KNN (VH+VL) | 0.691 | 0.736 | 0.748 | 0.742 | 0.358 | 0.732 | 306 | 110 | 103 | 171 |

To determine whether their similar overall performance reflected equivalent predictions, we compared the neutralization probabilities assigned by the two CNNs on the test set (Supplementary Figure 2A). Predicted probabilities were positively correlated (Spearman ρ = 0.765), but classification agreement was 76.7% (Cohen’s κ = 0.488), with 161 of 690 antibodies (23.3%) receiving discordant classifications. Among discordant classifications, the CDR-based and VH+VL-based models correctly classified 50.9% and 49.1%, respectively, indicating that neither sequence representation outperformed the other. Thus, although predictions from the two sequence representations were related, they were not interchangeable, supporting the use of both models in the subsequent prioritization strategy.

We then used the fine-tuned CDR and VH+VL AntiBERTy embeddings as input to a set of conventional classifiers for neutralization prediction, resulting in ten classifiers across the two sequence representations (Figure 1B). MCC values from conventional classifiers ranged from 0.323 to 0.398, and their ROC-AUC values ranged from 0.726 to 0.771 (Table 1). Among these models, CDR-based classifiers generally achieved higher MCC values than their VH+VL counterparts. CDR LightGBM produced the highest MCC (0.398), followed by CDR SVM (0.392). Predictions from the conventional classifiers were also highly concordant with those of the CNN using the corresponding sequence representation, with 93.2% agreement for CDR-based predictions (κ = 0.855) and 89.1% for VH+VL-based predictions (κ = 0.757).

We combined CNN predictions with conventional classifier votes to prioritize a smaller, neutralizer-enriched subset rather than maximize neutralizer recall (Figure 1C). We first evaluated enrichment against known labels in the test set. Of 93 high-priority test antibodies, 87 (93.5%) were neutralizing; 19 of 23 medium-priority antibodies (82.6%) were also neutralizing. Overall, 106 of 116 prioritized antibodies (91.4%) were classified as neutralizing, compared with 409 of 690 (59.3%) in the full test set (Supplementary Figure 2B). Thus, the consensus strategy increased the proportion of neutralizing antibodies while reducing the number of sequences selected for further evaluation. Together, these results indicate that antibody amino acid sequences contain information to support predicting neutralizing antibodies.

### Fine-tuned embeddings capture neutralization-related patterns

We next examined how fine-tuning affected the antibody representations generated by AntiBERTy. Before fine-tuning, UMAP projections of both the VH+VL and CDR embeddings showed substantial overlap between neutralizing and non-neutralizing antibodies (Figure 2A and 2D). After fine-tuning, the two classes showed clearer separation in both sequence representations, with their distribution reflecting experimentally measured WT IC_50_ values, particularly in the VH+VL embeddings (Figure 2B and 2E).

**Figure 2.**
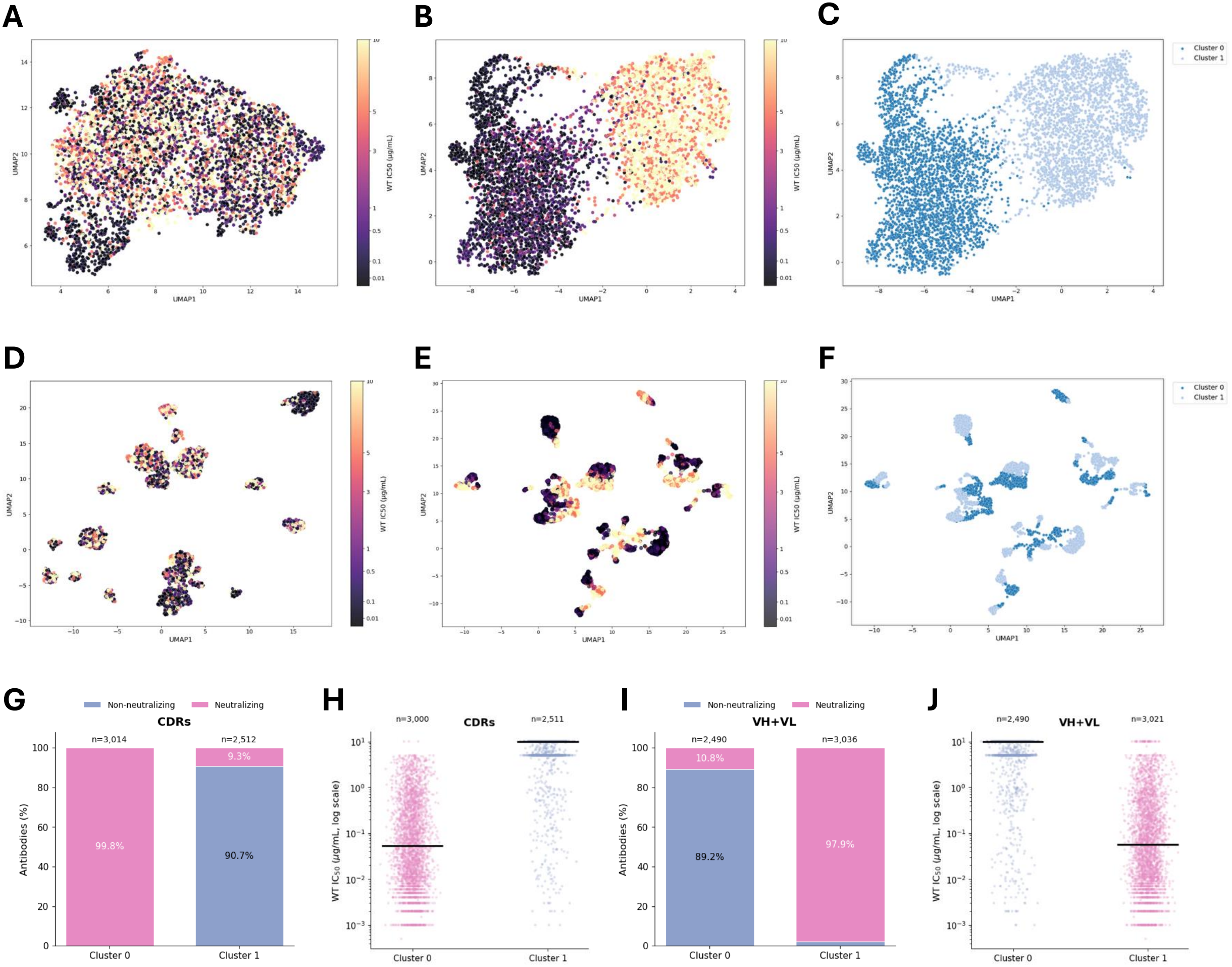
Changes in antibody embedding organization following fine-tuning for neutralization prediction. UMAP projections of antibody embeddings generated from concatenated heavy- and light-chain variable regions (VH+VL; A–C) and concatenated complementarity-determining regions (CDRs; D–F). Embeddings obtained before (A, D) and after (B, E) fine-tuning are colored according to experimentally measured neutralization activity against ancestral SARS-CoV-2 (WT). Each colored point represents an antibody from the training set, with color indicating its experimentally determined half-maximal inhibitory concentration value (IC_50_, µg/mL). Panels C and F show the two clusters identified by K-means (K = 2) using PCA-reduced embeddings. Clustering was performed in PCA space, whereas UMAP was used exclusively for visualization. G and I show the proportion of experimentally classified neutralizing and non-neutralizing antibodies within each Level-1 cluster for the CDR and VH+VL representations, respectively. H and J show the corresponding distributions of experimentally measured WT IC50 values within each cluster; individual antibodies are shown as points and horizontal black lines indicate the median. IC50 values are displayed on a logarithmic scale.

To characterize this structure more systematically, we performed two-level unsupervised K-means clustering on PCA-reduced embeddings (see Methods). At the first level, antibodies were divided into two groups that largely aligned with their neutralization profiles for both sequence representations (Figure 2C and 2F). For CDR embeddings, one cluster contained 3,014 antibodies, of which 3,008 (99.8%) were neutralizing, whereas the second contained 2,512 antibodies, of which 2,278 (90.7%) were non-neutralizing (Figure 2G). Similarly, for VH+VL embeddings, one cluster contained 3,036 antibodies, of which 2,973 (97.9%) were neutralizing, while the second contained 2,490 antibodies, of which 2,221 (89.2%) were non-neutralizing (Figure 2I). Cluster composition was significantly associated with experimental neutralization classification for both representations (Fisher’s exact test, p < 0.001; Figures 2H and 2J). Thus, the global organization of the embedding spaces after fine-tuning closely reflected the classification used during supervised training.

Each group was then analyzed independently with a second, higher-resolution clustering step. For the CDR embeddings, clustering metrics did not support a well-defined subdivision of either major cluster; therefore, second-level clustering was continued only for the VH+VL representation (Figure 3). Based on the silhouette score, eighteen subclusters were selected within each of the two first-level VH+VL clusters (Figure 3A, B). These subclusters largely retained the neutralization profiles of their respective parent clusters: the proportion of neutralizing antibodies ranged from 85.7% to 100% in subclusters derived from the neutralizer-enriched cluster and from 0% to 23.6% in those derived from the non-neutralizer-enriched cluster (Figure 3E).

**Figure 3.**
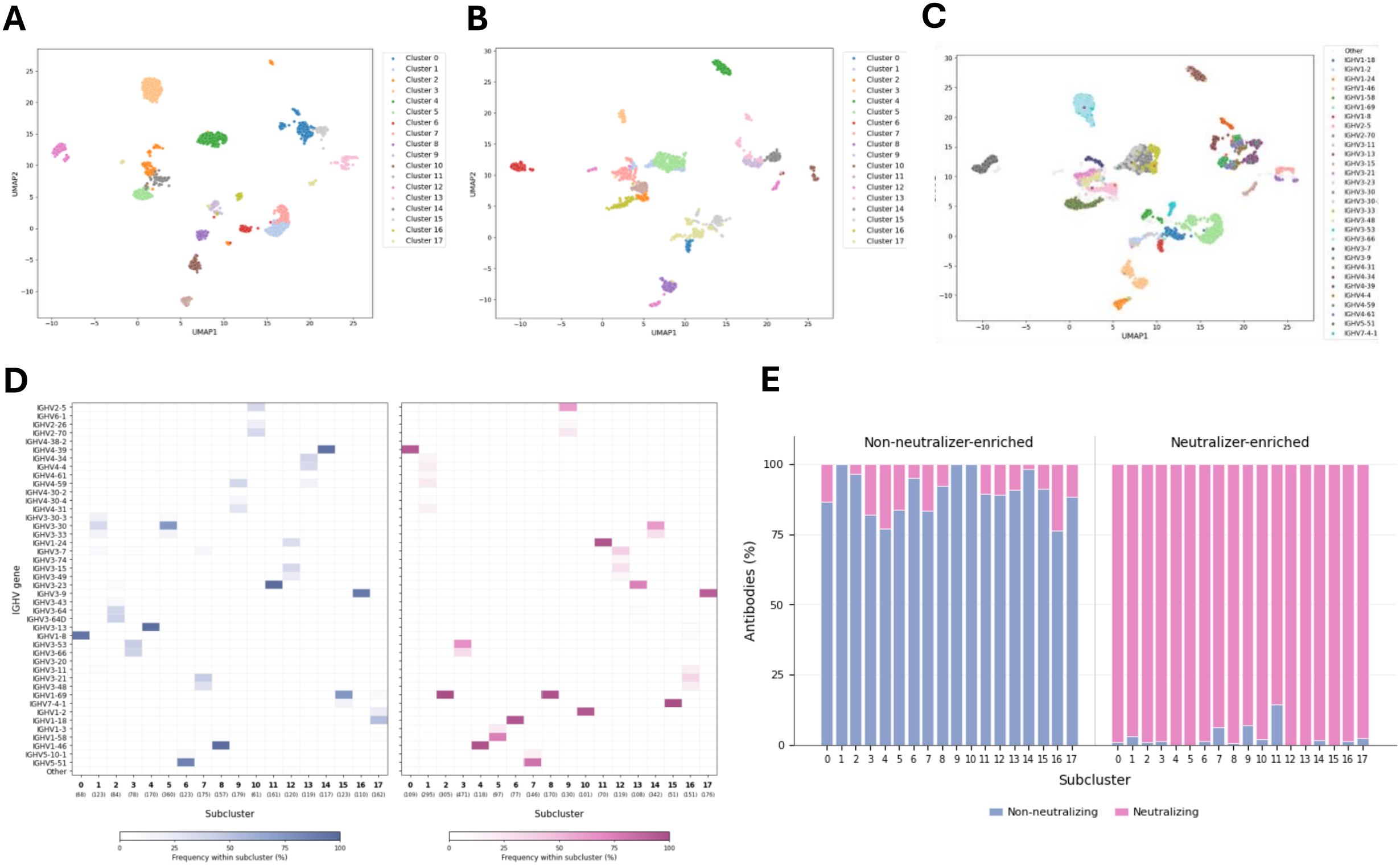
Organization of VH+VL antibody embeddings according to neutralization and IGHV gene usage. UMAP representation of fine-tuned VH+VL antibody embeddings showing the 18 subclusters identified independently within the non-neutralizer-enriched (A) and neutralizer-enriched (B) Clustering was performed by applying K-means (*K* = 18) to local PCA-reduced embeddings within each Level-1 cluster; UMAP coordinates were retained for visualization. (C) The same UMAP representation colored according to IGHV gene usage. (D) Distribution of IGHV genes across the 18 Level-2 subclusters within the non-neutralizer-enriched (left) and neutralizer-enriched (right) Level-1 clusters. Heatmap values indicate the relative frequency of each IGHV gene within each subcluster, with subcluster size shown in parentheses below the corresponding column. IGHV genes are displayed in the same order in both heatmaps to facilitate comparison. (E) Neutralization composition of the 18 Level-2 subclusters within each Level-1 cluster. Bars show the percentage of experimentally classified neutralizing and non-neutralizing antibodies within each subcluster. Subcluster numbering is specific to each Level-1 cluster.

We then examined whether the internal organization of the VH+VL embedding space was related to known antibody features. We colored the same UMAP representation shown in Figure 2E according to antibody germline gene usage (Figure 3C). Among these annotations, IGHV genes showed clear non-random distributions across several subclusters (Figure 3D), consistent with patterns observed in the UMAP projections and supported by permutation-based χ² tests showing significant differences in IGHV composition among the 18 subclusters within both the neutralizer- and non-neutralizer-enriched clusters (*p_perm* < 0.0001 for both). Post hoc Fisher’s exact tests with Benjamini–Hochberg correction identified significantly enriched IGHV genes in every subcluster, with individual IGHV genes accounting for more than 90% of the sequences in some subclusters. For example, IGHV1-69 and IGHV3-53 were strongly represented in specific neutralizing subclusters. Although IGHV usage was significantly associated with neutralization [χ²= 693.16, p < 0.001], antibodies using the same IGHV gene were found in both classes. Thus, the organization of the embedding space by neutralization could not be explained solely by IGHV usage. Together, these results indicate that fine-tuning reorganized AntiBERTy embeddings to better reflect neutralization status while retaining biological information, such as antibody germline gene usage.

### Computational screening identifies candidate neutralizing antibodies in an unlabeled dataset

We applied the trained models to an independent, unlabeled antibody dataset from individuals infected with the ancestral SARS-CoV-2 strain (Figure 1C). The dataset, derived from our recent study, included 25,621 VDJ sequences obtained from S1/RBD-enriched B cells (25). After sequence processing and restricting the analysis to antibodies with paired heavy- and light-chain information, we retained 22,784 antibody sequences for neutralization prediction. None of these antibodies matched any sequences in the labeled reference dataset by complete VH+VL sequence or concatenated CDR sequence.

We then combined predictions from the CDR- and VH+VL-based AntiBERTy-CNN models with those from the conventional machine-learning classifiers to produce a consensus prioritization (see Methods). This approach identified 374 antibodies as potential neutralizing candidates, reducing the initial set of 22,784 antibodies to 1.64% of the original search space. Notably, five antibodies previously characterized from the same repertoire (25) : 01n21, 19n24, 01n26, 01n27, and 01n31, were also identified as high-priority candidates.

We next examined the sequence characteristics of the 374 prioritized candidates. Among these antibodies, IGHV1-69 (20.4%), IGHV3-53 (18.5%) were among the most frequently represented heavy-chain V genes, while IGKV3-20 (14.6%) was among the most frequent light-chain V genes (Figure 4A-D). Comparison with non-prioritized antibodies identified significant enrichment of several IGHV genes, including IGHV1-45, IGHV1-58, IGHV3-53, IGHV3-66, IGHV1-69, and IGHV3-72 (Fisher’s exact tests with Benjamini–Hochberg correction, FDR < 0.05; Figure 4I). Significant enrichment was also observed for several light-chain V genes, including IGKV3-20, IGLV1-40, IGKV1-9, IGKV1-39, and IGKV1-17 (Figure 4K). Differences were also observed in heavy- and light-chain J gene usage and immunoglobulin class distributions (Figure 4E–H). In particular, prioritized antibodies showed a lower proportion of IgM and higher proportions of several IgG subclasses, with significant associations observed for heavy-chain immunoglobulin classes (Figure 4J).

**Figure 4.**
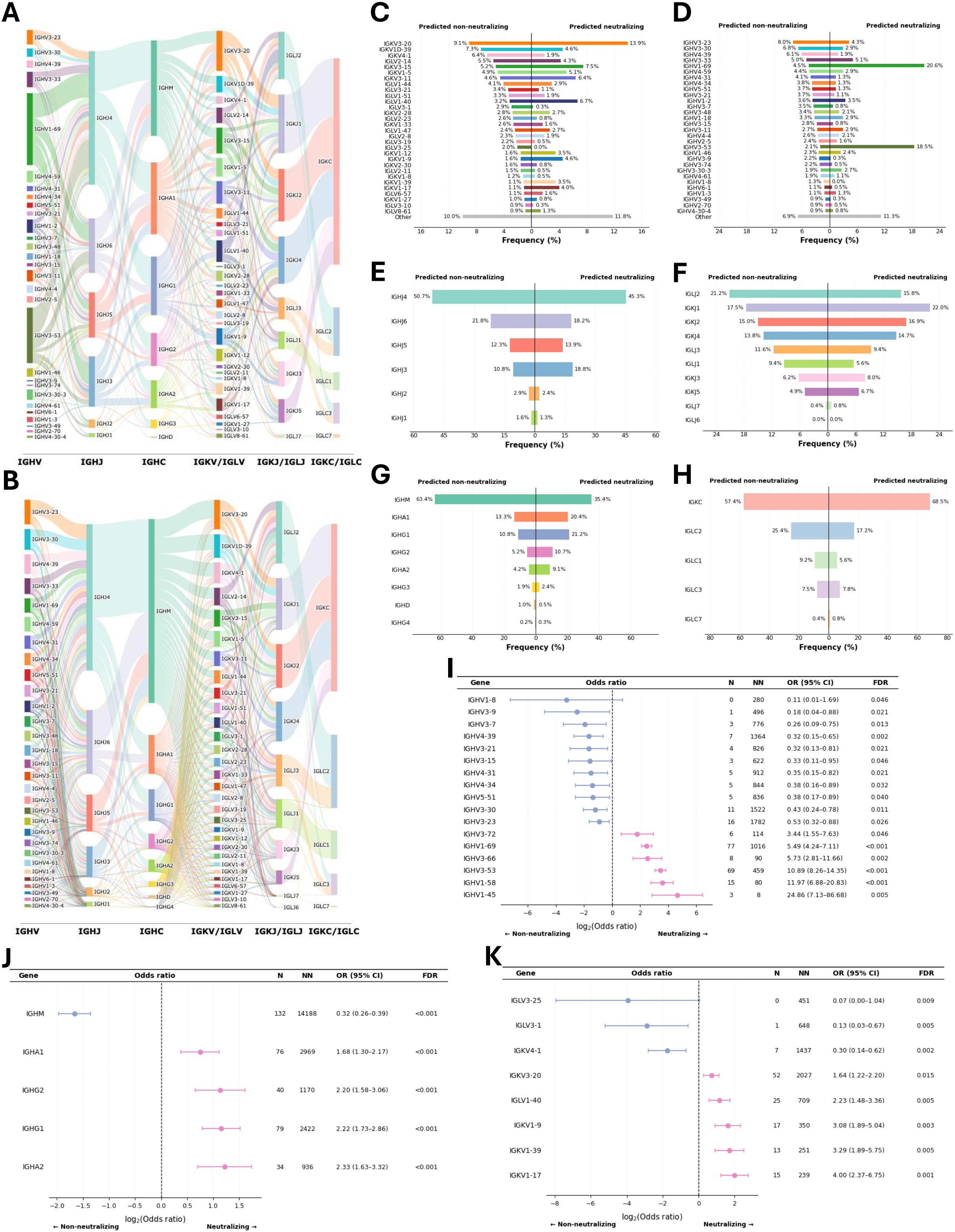
Germline gene usage and associations with predicted neutralization in the unlabeled antibody dataset. Antibodies were grouped according to the computational prioritization results as predicted neutralizing. **(A–B)** Sankey diagrams showing germline gene and constant-region usage across heavy- and light-chain sequences for predicted non-neutralizing (A) and predicted neutralizing (B) antibodies. Flows represent consecutive relationships from IGHV to IGHJ, IGHC, IGKV/IGLV, IGKJ/IGLJ, and IGKC/IGLC. **(C–H)** Comparison of germline gene and constant-region frequencies between predicted non-neutralizing (left) and predicted neutralizing (right) antibodies for IGHV (C), IGKV/IGLV (D), IGHJ (E), IGKJ/IGLJ (F), IGHC (G), and IGKC/IGLC (H). Bars indicate the percentage of antibodies assigned to each category within each group; colors correspond to the germline or constant-region categories used throughout the figure. **(I–K)** Forest plots showing germline features significantly associated with predicted neutralization for IGHV (I), IGKV/IGLV (J), and IGHC (K). Points represent odds ratios on a log₂ scale and horizontal lines indicate 95% confidence intervals. Positive log₂ odds ratios indicate enrichment among predicted neutralizing antibodies, whereas negative values indicate enrichment among predicted non-neutralizing antibodies. N and NN indicate the number of predicted neutralizing and predicted non-neutralizing antibodies, respectively, within each germline category. Statistical significance was assessed using two-sided Fisher’s exact tests followed by Benjamini–Hochberg correction for multiple testing; only associations with FDR < 0.05 are shown.

Because prioritized and non-prioritized antibodies differed in germline gene usage, we further examined whether computational prioritization was associated with differences in CDR sequence characteristics and whether these differences could be explained by CDR length or germline composition. CDR length distributions differed significantly between prioritized and non-prioritized antibodies for CDRH1, CDRH3, CDRL1, and CDRL2 (χ² tests with Benjamini–Hochberg correction, FDR < 0.01 for all comparisons), whereas no significant differences were detected for CDRH2 or CDRL3. However, the corresponding effect sizes were small (Cramér’s V = 0.035–0.061), indicating that the overall differences in CDR length distributions were modest (Supplementary Figure 3)

We next examined whether computational prioritization was associated with differences in CDR amino-acid composition and whether these patterns persisted after accounting for CDR length (Supplementary Figures 4-7; see Methods). Of 120 CDR–amino-acid comparisons, 61 were significant (Mann–Whitney U tests with Benjamini–Hochberg correction, FDR < 0.05). After repeated exact-length matching, 56 of these 61 associations remained robust based on the magnitude and stability of the rank-biserial correlation across resampling iterations (Figure 5). Prominent differences among prioritized antibodies included increased valine and reduced tyrosine in CDRH1, reduced serine in CDRH2, increased proline and reduced tyrosine in CDRH3, and reduced tyrosine in CDRL1. Consistent with these amino-acid-level differences, 32 of 102 physicochemical comparisons were significant (Mann–Whitney U tests with Benjamini–Hochberg correction, FDR < 0.05), of which 31 remained robust after exact-length matching. These included increased hydrophobic/nonpolar composition in CDRH1 and CDRH2, reduced aromatic composition in CDRH1, CDRH3, and CDRL1, and increased proline content in CDRH3 (Supplementary Figure 6). Together, these results indicate that the sequence-composition differences associated with computational prioritization were largely retained when CDR length was controlled.

**Figure 5.**
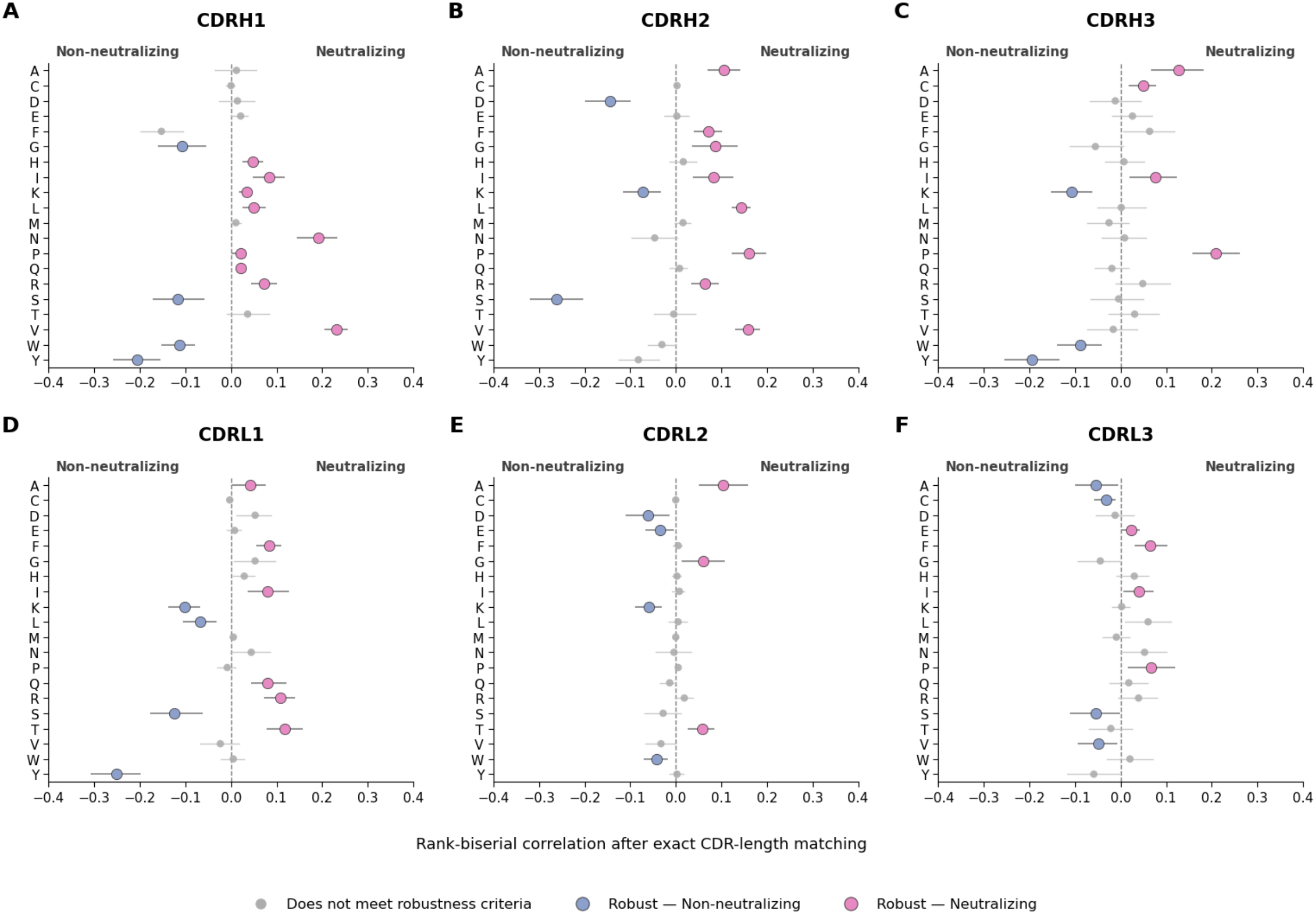
Global CDR amino acid composition differences between predicted neutralizing and non-neutralizing antibodies after controlling for CDR length. Global amino acid composition was compared between antibodies classified as neutralizing and non-neutralizing by the computational prioritization framework for (A) CDRH1, (B) CDRH2, (C) CDRH3, (D) CDRL1, (E) CDRL2, and (F) CDRL3. For each antibody, the frequency of each amino acid was calculated across the complete sequence of the corresponding CDR, irrespective of residue position. Differences between prediction groups in the complete dataset were evaluated using two-sided Mann–Whitney U tests, with Benjamini–Hochberg correction for multiple testing. To account for differences in CDR-length distributions between prediction groups, all neutralizing antibodies were retained and non-neutralizing antibodies were randomly sampled within each exact CDR length to reproduce the neutralizing-group length distribution. This procedure was repeated 1,000 times. Points represent the median rank-biserial correlation across the exact-length-matched iterations, and horizontal lines indicate the empirical 95% interval (2.5th–97.5th percentiles). Positive values indicate higher amino acid frequencies in predicted neutralizing antibodies, whereas negative values indicate higher frequencies in predicted non-neutralizing antibodies. Associations were considered robust when they were significant in the complete dataset (Mann–Whitney U test, FDR < 0.05), retained the same effect direction in ≥95% of length-matched iterations, and their empirical 95% interval did not cross zero. Robust associations are shown in pink or blue according to the direction of the effect, whereas associations not meeting these robustness criteria are shown in gray.

Because germline genes were differentially represented between prioritized and non-prioritized antibodies, we further evaluated whether these associations persisted after simultaneously controlling for V-gene usage and exact CDR length (see Methods). Repeated matched comparisons showed that 43 of the 56 amino-acid associations that were robust after length matching remained robust after V-gene and length matching, based on the stability and empirical distribution of rank-biserial correlations across resampling iterations (Supplementary Figure 7). Several associations were attenuated, indicating that differential germline usage contributed to part of the observed sequence-composition patterns, whereas others persisted within the same V-gene and CDR-length backgrounds. For CDR3, a more stringent sensitivity analysis additionally controlled for J-gene usage; six of seven CDRH3 and six of eight CDRL3 associations that were robust after length matching remained robust after V-gene, J-gene, and exact-length matching. Together, these analyses indicate that many CDR compositional patterns associated with computational prioritization persisted after accounting for both CDR length and germline gene usage.

To further reduce the number of candidates for experimental validation and favor candidates with sequence characteristics previously associated with neutralization across SARS-CoV-2 variants, we applied a second selection step using conventional criteria, including similarity to previously reported broadly neutralizing antibodies, isotype, and germline gene usage previously associated with neutralization. This additional filtering reduced the 374 computationally prioritized candidates to 23 antibodies for experimental validation. Overall, the computational prioritization reduced the initial search space from 22,784 antibodies to 374 candidates, representing an approximately 61-fold reduction. This smaller set could then be further refined using established biological and sequence-based selection criteria, ultimately yielding 23 candidates for experimental testing (Table 2).

**Table 2.** Sequence characteristics of antibodies selected for experimental evaluation. Germline gene assignments and amino acid sequences of the heavy- and light-chain complementarity-determining regions (CDRs) are shown for the 23 antibodies selected for experimental evaluation. Isotype refers to the isotype assigned to the original antibody sequence; all antibodies were recombinantly produced as IgG1. The presence of sequence motifs identified during candidate characterization is indicated as Yes or No. Antibodies listed under “Previously recovered” were also identified by the computational prioritization procedure but had been previously characterized (García-Vega et al., 2023) and were therefore not included in the 23-antibody experimental panel.

|  |  | **Germline lines** |  |  |  | **CDR sequences** |  |  |  |  |  |  |
| **Antibody** | **Isotype** | **IGHV** | **IGHJ** | **IGLV** | **IGLJ** | **CDRH1** | **CDRH2** | **CDRH3** | **CDRL1** | **CDRL2** | **CDRL3** | **Motiff** |
|---|---|---|---|---|---|---|---|---|---|---|---|---|
| mAb07829 | IgM | IGHV1-69 | IGHJ6 | IGKV1-17 | IGKJ4 | GGTFSSYA | IIPILGIA | ARDRIVVVVAATLNYYGMDV | QGIRND | AAS | LQHNSYPT | Yes |
| mAb00916 | IgM | IGHV1-69 | IGHJ6 | IGKV1D-39 | IGKJ1 | GGTFSSYA | IIPIFGIA | ASRPRTTVERPNYYGMDV | QSISSY | AAS | QQSYSTPQT | Yes |
| mAb21502 | IgM | IGHV1-69 | IGHJ6 | IGKV3-20 | IGKJ1 | GGTFSSYT | IIPILGIA | ARDPLPPVRRFGELSPYGMDV | QSVSSSY | GAS | QQYGSSPLT | Yes |
| mAb00206 | IgG3 | IGHV3-53 | IGHJ4 | IGLV1-40 | IGLJ2 | GFTVSGNF | IYSGGST | ARESRSGYYYYFDY | SSNIGAGYD | GNI | QSYDSSLSGVV | Yes |
| mAb00907 | IgM | IGHV1-69 | IGHJ6 | IGKV1-12 | IGKJ4 | GGTFSSYT | IIPILGIA | ARDHGVAARPDYYYGMDV | QGISSW | AAS | QQANSFPFT | Yes |
| mAb07870 | IgM | IGHV1-69 | IGHJ3 | IGKV1-17 | IGKJ4 | GGTFSSYT | IIPILGIA | ARLGIYYDSSGYLRDDAFDI | QGIRND | AAS | LQHNSYPSLT | Yes |
| mAb15060 | IgG1 | IGHV3-53 | IGHJ4 | IGKV1D-39 | IGKJ2 | GFIVSSNY | IYSGGST | ARDAGPYGIDS | QSISSY | GAS | QQSYSTPPYT | No |
| mAb01514 | IgG1 | IGHV1-69 | IGHJ3 | IGKV1-5 | IGKJ4 | GGTFSSYT | IIPILGIA | ATTMILVAKPRDAFDI | QSISSW | DAS | QQYDSYSPIT | Yes |
| mAb22602 | IgG1 | IGHV3-53 | IGHJ4 | IGKV1-8 | IGKJ1 | GFIVSRNY | IYSGGTT | ARDYGDFYFDY | QGISSY | AAS | QQYYSYPRT | Yes |
| mAb22607 | IgG1 | IGHV3-53 | IGHJ6 | IGKV1-9 | IGKJ2 | GIIVSRNY | LYSGGST | ARDLAVYGMDV | QGISSD | AAS | QQLNTYPPA | Yes |
| mAb16643 | IgG1 | IGHV3-53 | IGHJ4 | IGKV1-5 | IGKJ2 | GFTVSGNY | IYSGGST | ARAFSTSSEF | QSISSW | KAS | HQYNSYST | No |
| mAb16644 | IgG1 | IGHV3-53 | IGHJ4 | IGKV3-11 | IGKJ5 | GFTVSGNY | IYSGGST | ARAFSTSSEF | QSVSSY | DAS | QQRSNWPT | No |
| mAb22557 | IgG1 | IGHV1-58 | IGHJ3 | IGKV3-20 | IGKJ1 | GFTFTTSA | IVVGSGNT | AAPYCSSTSCSDAFDI | QSVSSSY | GPS | QQYGSSPWT | No |
| mAb11441 | IgG1 | IGHV1-58 | IGHJ3 | IGKV3-20 | IGKJ1 | GFTFTSSA | IVVGSGNT | AAPYCSGGSCQDAFDI | QSVSSSY | GAS | QQYGSSPWT | No |
| mAb22561 | IgG1 | IGHV1-58 | IGHJ3 | IGKV3-20 | IGKJ1 | GFTFSSSA | IVVGSGNT | AAPHCNRSTCYDGFDL | QSVSSSY | GAS | QQYGSSPWT | Yes |
| mAb22830 | IgG1 | IGHV3-53 | IGHJ4 | IGLV1-40 | IGLJ2 | EFTVSSNY | IYSGGST | ARTLYSSSSYFDY | SSNIGTGYD | GNN | QSYDNSLSADVV | Yes |
| mAb22562 | IgG1 | IGHV1-58 | IGHJ3 | IGKV3-20 | IGKJ1 | GFTFTTSA | IVVGSGNT | AAPYCNTTSCRDGFDI | QSVRSSY | GAS | QQYGTSPWT | No |
| mAb22776 | IgG1 | IGHV1-69 | IGHJ6 | IGLV1-40 | IGLJ2 | GGPFSTYP | IIPIFGAT | ARDRGYSGYGPNYYMDV | SSNIGAPYD | GDS | QSYDSSLSGSV | Yes |
| mAb22742 | IgG1 | IGHV1-58 | IGHJ3 | IGKV3-20 | IGKJ1 | GFTFSSSA | IVVGSGNT | AAPYCGRDCYDGFNI | QSVRSSY | GAS | QQYDISPWT | Yes |
| mAb22560 | IgG1 | IGHV1-58 | IGHJ3 | IGKV3-20 | IGKJ1 | GFTFYSSA | IVIGSGNT | AAPYCSRTTCRDGFDI | QSVSSSY | GAS | QQYGSSPWT | No |
| mAb22829 | IgG1 | IGHV3-53 | IGHJ4 | IGLV1-40 | IGLJ2 | EFIVSANY | IYSGGST | ARGLYSSSSYFDY | SSNIGAGYD | GNS | QSYDSSLSADVV | Yes |
| mAb22558 | IgG1 | IGHV1-58 | IGHJ3 | IGKV3-20 | IGKJ1 | GFTFSNSA | IVVGSGKT | AANSCSGSTCYDAFDI | QSVSSSY | GAS | QQYGSSPWT | No |
| mAb22559 | IgG1 | IGHV1-58 | IGHJ3 | IGKV3-20 | IGKJ1 | GFTFTSSA | IVVGSGNT | AAPFCSSTTCQDAFDI | QSVSSSY | GAS | QQYGNSPWT | No |
| **Previously recovered (Garcia-Verga et al., 2023)** |  |  |  |  |  |  |  |  |  |  |  |  |
| 01n21 | IgG1 | IGHV3-53 | IGHJ6 | IGKV3-20 | IGKJ1 | GITVSRNY | IYSGGST | AREAYGMDV | QSGSSSY | GAS | HQYGSSPGT | Yes |
| 01n26 | IgG1 | IGHV3-53 | IGHJ4 | IGKV3-20 | IGKJ1 | GFTVSSNY | IYPGGST | ARDYGDLYFDF | QSVSNSY | GAS | QQYGSSSRT | Yes |
| 01n27 | IgG1 | IGHV3-53 | IGHJ6 | IGKV1-9 | IGKJ2 | GITVSSNY | VYSGGST | ARDLVSYGMDV | QGISNY | AAS | QQLNSDLYT | Yes |
| 01n31 | IgG1 | IGHV2-5 | IGHJ4 | IGLV2-14 | IGLJ2 | GFSLTTSGVG | IYWDDDK | VHHTITTIFDY | SSDIGAFNY | DVN | SSYTTSSTV | No |

### Experimental validation of prioritized antibodies

We produced and evaluated binding of the 23 selected antibodies (see Methods). Because the computational models were trained on neutralization data for the ancestral virus, whereas the secondary candidate selection prioritized antibodies with potential for broader recognition, we assessed binding against RBDs from multiple SARS-CoV-2 variants.

As an initial screen, we tested antibody-containing culture supernatants against recombinant WT S1 and RBD proteins from WT, earlier variants of concern (Alpha, Delta), and several Omicron sublineages (BA.1, BA.2, BA.4/5, BQ.1.1, XBB.1, and XBB.1.5) (Figure 6; Methods). Eighteen of the 23 antibodies showed detectable recognition of WT RBD, while their recognition profiles across the variant panel were heterogeneous. Several antibodies also recognized one or more Omicron sublineages. Notably, mAb22776, mAb00916, and mAb01514 showed detectable recognition across all the Omicron sublineages tested. Thus, the screening identified antibodies with distinct RBD-recognition patterns across the SARS-CoV-2 variant panel.

**Figure 6.**
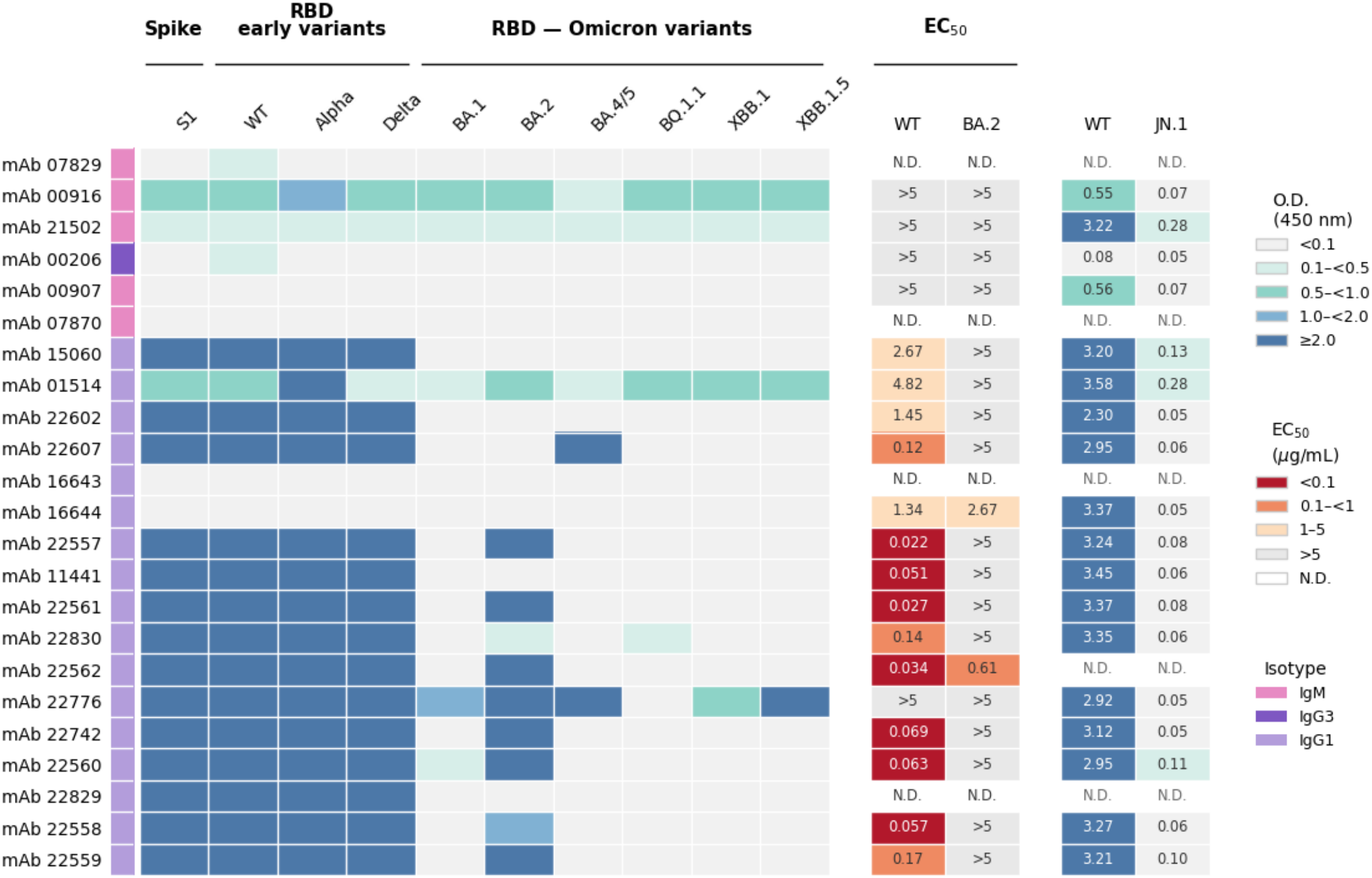
Experimental binding characterization of computationally selected antibodies. Twenty-three antibodies selected following computational prioritization were evaluated by ELISA. Initial screening was performed using antibody-expressing supernatants against S1 and RBDs from WT, Alpha, Delta, BA.1, BA.2, BA.4/5, BQ.1.1, XBB.1, and XBB.1.5. Binding signals are shown as optical density (O.D.) at 450 nm and grouped into the indicated ranges. For antibodies showing binding in the initial screening, binding EC₅₀ values were determined against WT and BA.2 RBD using serial antibody dilutions; values above the tested concentration range are indicated as >5 µg/mL, and measurements not determined are indicated as N.D. Purified antibodies were additionally evaluated against WT and JN.1 RBD at 50 µg/mL, with O.D. values representing the mean of duplicate measurements. Antibody isotypes are indicated by the colored annotation alongside the heatmap.

Following the initial screening, we purified 19 of the 23 antibodies in sufficient quantity and quality for concentration-dependent binding analysis against WT and Omicron BA.2. Fourteen antibodies showed measurable concentration-dependent binding to WT RBD, with EC₅₀ values within the evaluated concentration range. Two of these antibodies yielded measurable EC₅₀ values within the evaluated concentration range for BA.2: 22562 had an EC₅₀ of 0.6061 µg/mL, and 16644 had an EC₅₀ of 2.667 µg/mL. The remaining candidates did not produce sufficient concentration-dependent binding to BA.2 to determine an EC₅₀ within the tested range.

Because some antibodies showed weak or undetectable binding within the concentration range used for titration (2.82 × 10⁻⁵ to 5 µg/mL), we performed an additional binding assay at 50 µg/mL against WT and JN.1 RBD, a more recent Omicron lineage. At this concentration, all but one antibody showed detectable binding to WT RBD, while mAb01514 and mAb21502 also showed detectable recognition of JN.1 RBD. Together, these results support using computational approaches to reduce the search space for candidate antibodies for experimental characterization and to recover antibodies with both WT reactivity and, in some cases, cross-variant binding.

## Discussion

In this study, we showed that antibody-specific protein language model representations can support the computational prioritization of neutralizing antibodies from amino acid sequences alone, reducing the number of sequences requiring downstream evaluation. Fine-tuning AntiBERTy enabled the development of predictive models using complete VH+VL sequences and concatenated CDRs, with both representations providing useful but partially distinct information for neutralization prediction.

The VH+VL and CDRs-based AntiBERTy-CNN models showed complementary performance. The VH+VL model achieved the highest recall and ROC-AUC, indicating greater sensitivity in identifying neutralizing antibodies and stronger overall discrimination between neutralizing and non-neutralizing classes. In contrast, the CDR-based model achieved the highest precision and MCC, indicating that its positive predictions contained fewer false positives and that it provided a more balanced overall classification. This difference is biologically plausible given the distinct information contained in each representation. CDRs constitute major components of the antibody paratope and frequently mediate direct antigen contacts. However, antibody recognition is not determined exclusively by CDR sequence. Framework residues can influence CDR conformation, VH–VL orientation, stability, and antigen recognition (26–28), while the complete variable regions additionally retain information associated with germline origin and somatic mutations outside the CDRs. Consistent with this interpretation, predictions from the two CNNs were correlated but not interchangeable: 23.3% of antibodies in the test set received discordant classifications, and neither representation consistently outperformed the other among these discordant cases. Thus, retaining both representations allowed the prioritization strategy to incorporate partially complementary sequence information rather than relying on a single representation of the antibody variable regions.

Fine-tuned embeddings of both representations showed clear separation between neutralizing and non-neutralizing antibodies, while VH+VL embeddings also exhibited pronounced IGHV-associated structure, suggesting that the VH+VL representation retained broader biological information about antibody sequence background. Although IGHV usage was significantly associated with neutralization, antibodies using the same IGHV gene occurred in both classes. The organization of the fine-tuned embedding space, therefore, could not be explained solely by germline identity. This observation is consistent with the complex relationship between antibody sequence and function, in which germline usage provides only part of the sequence context that ultimately determines antigen recognition and neutralization. This interpretation was further supported by the sequence characteristics of antibodies selected from the independent unlabeled repertoire. Although prioritized and non-prioritized antibodies differed in germline usage, the distinction between these groups was not limited to germline identity or simple differences in CDR length. Differences in CDR amino-acid and physicochemical composition frequently persisted when antibodies were compared within equivalent CDR-length and germline backgrounds, indicating that prioritization was also associated with finer-scale variation in CDR sequence composition. At the same time, the attenuation of some associations after controlling for germline usage indicates that germline composition contributed to part of these patterns rather than representing an entirely independent source of variation. Together, these observations suggest that the prioritized set was characterized by sequence differences operating at multiple levels, from germline usage to local CDR composition. Importantly, these compositional patterns should not be interpreted as individual determinants of neutralization or as direct evidence of the sequence features used by the models. Rather, they show that the distinction between prioritized and non-prioritized antibodies cannot be reduced to a single coarse sequence characteristic.

The complexity of the relationship between antibody sequence and function is particularly relevant when considering sequence similarity as a surrogate for antibody function. SARS-CoV-2 antibody responses include recurrent germline genes and convergent antibody classes (29–31), but antibodies sharing germline usage or high overall sequence identity can nevertheless differ substantially in antigen recognition and neutralization. Conversely, antibodies with different sequences can converge toward similar binding properties (32, 33). These considerations are important for sequence-based prediction because they suggest that functional information cannot be reduced to global sequence identity or germline assignment alone. They also motivate the use of learned sequence representations capable of integrating variation distributed across the antibody sequence rather than relying exclusively on predefined features such as germline assignment, CDR length, or global sequence identity.

At the same time, the presence of related antibodies in curated datasets remains an important consideration when evaluating model generalization. Curated datasets of experimentally characterized SARS-CoV-2 antibodies do not represent random samples of the human antibody repertoire and can be enriched for recurrent clonotypes, frequently studied germline genes, and antibodies selected for particular functional properties. Consequently, the germline patterns observed among prioritized candidates may reflect both genuine biological associations with neutralization and characteristics represented in the training data (34). Future studies using larger datasets could incorporate similarity- or clonotype-aware data partitions to provide a more stringent evaluation of performance on increasingly sequence-divergent antibodies.

The practical value of the framework was demonstrated through its application to an independent unlabeled antibody repertoire. On the labeled test set, the prioritization strategy achieved 91.4% precision, compared with a neutralizer prevalence of 59.3% in the complete test set. When applied to an independent unlabeled repertoire, it reduced to 374 of 22,784 sequences (1.6%), which were further refined to 23 antibodies using additional sequence- and biology-informed criteria. Experimental characterization showed that most selected antibodies recognized WT RBD, while some retained binding to later variants, including Omicron. These results support the use of sequence-based prediction as an intermediate screening step between high-throughput repertoire sequencing and resource-intensive experimental characterization. The experimental results also illustrate why antibody function is difficult to infer from conventional sequence criteria alone. A group of highly related antibodies comprising mAb22557, mAb22558, mAb22559, mAb22560, mAb22561, and mAb22562 showed strong recognition of WT RBD, yet only mAb22562 exhibited measurable concentration-dependent recognition of BA.2 (Supplementary Table 1). Similarly, mAb16643 and mAb16644 shared an identical heavy chain but differed in their light chains and showed different experimental behavior. These examples illustrate that relatively limited sequence differences, particularly within CDRs or through alternative heavy–light chain pairing, can accompany substantial differences in antibody recognition. Thus, high global sequence similarity does not necessarily imply functional equivalence, reinforcing the importance of considering paired-chain sequence context rather than relying exclusively on germline assignment or overall sequence identity.

An additional observation was the recovery of antibodies capable of recognizing antigenically divergent variants that were not present when the unlabeled repertoire was generated. In particular, mAb01514 and mAb21502, isolated from individuals infected with the ancestral SARS-CoV-2 and without vaccination, showed detectable recognition of JN.1 RBD. Although their binding signals were relatively weak and were observed at high antibody concentrations (50 µg/mL), the observation is notable because JN.1 emerged after the antibodies were isolated and accumulated substantial antigenic divergence from ancestral SARS-CoV-2. Moreover, sequence comparison did not reveal an obvious relationship with previously characterized antibodies that would alone have predicted JN.1 recognition. These findings suggest that repertoires generated following exposure to an early viral strain can contain rare antibodies with cross-variant recognition, although functional breadth will require confirmation by neutralization assays. It is also important to note that our model was able to predict antibodies with broad recognition capacities. Beyond its relevance for computational screening, this observation highlights the intrinsic diversity of human antibody repertoires and their potential to generate cross-reactive responses against future viral variation.

While our framework showed clear potential to reduce the antibody search space, we should consider the following limitations. We evaluated only one pretrained antibody language model and trained exclusively on ancestral-strain neutralization, so the models do not directly predict breadth across variants. Only a small subset of selected antibodies was characterized, primarily through binding rather than neutralization assays. Testing a larger, less selectively sampled set with direct neutralization measurements is necessary to evaluate predictive performance prospectively. Redundancy and recurrent clonotypes in curated reference datasets may inflate apparent generalization, motivating similarity- or clonotype-aware evaluation. Integration with structural information may provide complementary information, and *in silico* screening approaches could further improve the identification.

Despite these limitations, our study provides a proof of concept that pretrained antibody language models can support sequence-based neutralization prediction and help reduce the experimental search space. As paired antibody repertoire sequencing continues to expand the number of available sequences, sequence-based computational prioritization may serve as a useful bridge between repertoire-scale sequencing and functional antibody characterization, enabling faster prioritization of large repertoires and offering potential value for therapeutic antibody development and for improving preparedness against emerging infectious diseases.

## Materials and methods

### Dataset curation and preparation

#### SARS-CoV-2 monoclonal antibody dataset compilation

We compiled a dataset of mAbs targeting the SARS-CoV-2 Spike (S) protein through a PubMed (NCBI) literature search using the keywords “neutralizing antibodies” and “SARS-CoV-2”. Information was collected from 377 articles published between 2020 and 2024. The heavy- and light-chain variable regions (VH and VL) sequences were obtained directly from the publications when available, retrieved from the reported GenBank accession numbers, or obtained from the Coronavirus Antibody Database (CoV-AbDab; last updated February 2024) (23). We collected neutralization data as half-maximal inhibitory concentration (IC₅₀) values from pseudovirus- or live-virus-based neutralization assays, retaining measurements in µg/mL or ng/mL and converting the latter to µg/mL. The complementarity-determining regions CDRH1, CDRH2, CDRH3, CDRL1, CDRL2, and CDRL3 were identified from the variable-region amino acid sequences using AbRSA with the IMGT numbering scheme (35).

#### Dataset setup

We excluded non-human, sequences with incomplete VH/VL or non-standard residues (e.g., X or gaps), and sequenceswith VH length outside 100–150 amino acids for VH or VL length outside 100–120. Multiple IC₅₀ measurements for an antibody–variant pairs were aggregated using the median to limit the influence of outliers and inter-study variability. Measurements reported above the assay’s upper limit (e.g., “>” values) were classified as non-neutralizing regardless of the reported detection limit. Non-numerical annotations explicitly indicating a lack of neutralization, such as “NN”, “nn”, or “non-neutralizing”, were also assigned to the non-neutralizing class. Antibodies with IC₅₀ ≤ 5 µg/mL were classified as neutralizing, whereas those with IC₅₀ > 5 µg/mL were classified as non-neutralizing. For model training, we used only neutralization data against the ancestral (WT) SARS-CoV-2 strain, for which the most extensive neutralization data were available in the curated dataset. Neutralizing antibodies were assigned to the positive class (1), and non-neutralizing antibodies to the negative class (0). We generated two sequence representations: First, the VH and VL amino acid sequences were concatenated to form a paired heavy–light variable-region representation (VH–VL); second, CDRH1, CDRH2, CDRH3, CDRL1, CDRL2, and CDRL3 were concatenated to form a CDR-only representation. These representations were used independently as inputs for model training and evaluation. The final dataset comprised 6,907 antibodies.

### Modeling

#### AntiBERTy fine-tuning

We randomly split the dataset into mutually exclusive training (80%, n=5,526), validation (10%, n=690), and test (10%, n=691) subsets using stratified sampling to preserve the relative representation of neutralizing and non-neutralizing antibodies across all three partitions. We encoded both sequence representations using AntiBERTy (20), using the pretrained AntiBERTy_md_smooth checkpoint and native vocabulary. Sequences were converted to space-separated single-letter amino acid codes, tokenized using Hugging Face BertTokenizer (36), and padded within batches to a maximum of 512 tokens.

For each sequence, token-level representations from the final four AntiBERTy hidden layers were averaged, with padding positions masked before further processing. The resulting representations were passed through a one-dimensional convolutional classification head with 64 filters, a kernel size of 7, and padding of 1, followed by ReLU activation, two consecutive max-pooling layers of width 2, dropout (0.6), global average pooling across the sequence dimension, and a 64-to-1 linear output layer. The output logit was converted to a neutralization probability via a sigmoid function. During fine-tuning, only the first AntiBERTy transformer encoder layer was frozen, while the remaining parameters and the convolutional classification head were jointly optimized. Separate models were trained for the VH+VL and CDR representations.

Models were trained for up to 40 epochs with focal binary cross-entropy (α = 0.25, γ = 2), AdamW (30; learning rate and weight decay 1 × 10⁻⁴), and batch size 32. The learning rate was halved after two epochs without validation-loss improvement; checkpoints and early stopping were based on validation MCC, with patience of two epochs. We did not apply over- or undersampling during AntiBERTy fine-tuning. A predicted probability >0.50 was used to assign the positive class. Random seeds were set to 42 for *Python*, *NumPy*, *PyTorch*, *CUDA*, and the training data sampler.

#### Embedding extraction and conventional machine learning classifiers

Before and after fine-tuning, token representations averaged across the final four transformer layers were attention-mask mean-pooled into 512-dimensional embeddings for each sequence. Post-fine-tuning embeddings were used to train five classifiers for each antibody sequence representation: support vector machine (SVM), random forest (RF), extreme gradient boosting (XGBoost), light gradient boosting machine (LightGBM), and k-nearest neighbors (k-NN) (37–40). GridSearchCV optimized hyperparameters and preprocessing on the training data, comparing no resampling, random oversampling, and random undersampling (41, 42), as well as feature selection using *SelectKBest,* PCA, RF, or XGBoost. The ensemble, therefore, consisted of ten conventional classifiers: five based on the VH+VL representation and five on the CDR representation. Each classifier cast a positive vote at predicted probability ≥0.50; preprocessing and models were saved as *joblib* pipelines.

#### Performance evaluation

Performance was assessed using loss, accuracy, precision, recall, F1 score, MCC, and area under the receiver operating characteristic (*ROC*) curve (*ROC-AUC*). Validation MCC served as the criterion for model selection. All classification metrics were computed using *scikit-learn* (41).

#### Embedding-space and clustering analysis

Pre- and post-fine-tuning AntiBERTy embeddings were standardized with *StandardScaler* and PCA-reduced to retain > 90% of the variance, with transformations fitted exclusively on training antibodies. For visualization, UMAP (43) was fitted to the first 50 training-set PCs using cosine distance, 50 neighbors, min_dist = 0.5, two dimensions, and random seed 42. Independently, K-means clustering was performed on the PCA coordinates to characterize the organization of the embedding space. To capture both broad and finer-scale patterns within this space, we used a two-level clustering strategy. The number of clusters (K) at each level was evaluated using the silhouette, Calinski–Harabasz, and Davies–Bouldin indices (44–46). K = 2 was selected to represent the broad organization of the embedding space. Each cluster was further subdivided to examine its internal structure. A second PCA was fitted to the antibodies within each cluster, followed by K-means clustering on the resulting local PCA coordinates, with K = 18 selected based on clustering metric evaluation.

### Candidate selection from an unlabeled private dataset

We analyzed an independent repertoire from nine convalescent individuals from our previous publication (25) that contained 22,784 paired heavy- and light-chain antibody sequences from SARS-CoV-2 S1/RBD-specific memory B cells. The original study was approved by the Ethics Committee of CIAD, A.C. (C.E.I./012-2/2020), and all participants provided written informed consent.

#### Candidate prioritization

Candidates were prioritized by VH+VL- and CDR-based CNN probabilities (thresholds 0.75–0.85), requiring a positive prediction from at least one CNN and five of ten conventional classifiers. VH and VL similarity to training antibodies was assessed separately using *edlib* prefiltering and global *Biopython PairwiseAligner* alignment (match 1, mismatch −1, gap open −10, gap extension −0.5) (47, 48). Candidates required ≥80% identity for both chains to at least one reference antibody. Final selection considered SARS-CoV-2-associated IGHV/IGHJ combinations (IGHV3-53/3-66, IGHV1-58, IGHV2-5, IGHV3-30, IGHV1-2, IGHV1-69) (49), isotypes (IgG1, IgG3, IgM, IgA1, IgA2), and recurrent neutralizing-antibody sequence motifs (50). Twenty-three candidates were selected for experimental binding evaluation.

#### Statistical analysis of germline gene and CDR sequence features

Germline V/J gene frequencies and combinations were compared between prioritized and non-prioritized antibodies using two-sided Fisher’s exact tests, excluding categories with fewer than 10 antibodies. Enrichment was summarized using odds ratios and 95% confidence intervals, with Benjamini–Hochberg adjustment (FDR < 0.05).

We compared the CDR length distributions using χ² tests, with Cramér’s V as an effect-size measure. Global amino-acid and physicochemical composition were compared using Mann–Whitney U tests and rank-biserial correlations, with Benjamini–Hochberg correction for multiple comparisons. To assess whether compositional differences persisted after accounting for CDR length, analyses were repeated over 1,000 exact-length-matched resampling iterations. Associations were considered robust when they were significant in the full dataset (FDR < 0.05), retained the same direction in ≥95% of iterations, and their empirical 95% effect-size interval excluded zero. Matching was extended to control simultaneously for V-gene usage and exact CDR length and, for CDRH3 and CDRL3, for V-gene, J-gene, and exact CDR length.

#### Software and reproducibility

Analyses used *Python* (3.12.2) (51), *pandas* (2.2.3), *NumPy* (2.1.3), *PyTorch* (2.5.1+cu121), *AntiBERTy* (0.1.3), *Transformers* (4.50.0), *scikit-learn* (1.6.1), and *Matplotlib* (52). Exact package versions and hardware specifications will be provided in the public repository.

### Experimental validation of selected candidates

#### Recombinant protein production and purification

RBD constructs for WT, Alpha, Beta, Gamma, Delta, BA.1, BA.2, and BA.4/5 were described by García-Vega et al. (2024); BQ.1, XBB.1, and XBB.1.5 constructs were kindly provided by Dr. Luca Varani (IRB, USI, Switzerland). The JN.1 RBD construct contained Spike residues Arg319–Lys529 (YP_009724390.1) (53) with JN.1 consensus mutations (54), a C-terminal GS linker, and His₆ tag. For antibody recombinant production, heavy- and light-chain variable regions were fused to human IgG1 heavy-chain (A9J5L_C) or lambda light-chain (S25749) constant regions. Codon-optimized genes were cloned into pcDNA3.1(−) (GenScript). Plasmids were propagated in *E. coli* TOP10 and purified with ZymoPURE kits (Zymo Research).

Proteins were transiently expressed in Expi293™ cells using PEI MAX (Kyfora Bio), with 30 µg of pDNA per 7.5 × 10⁷ cells (3 × 10⁶ cells/mL) a 1:10 DNA:PEI ratio, and a 1:2 heavy:light plasmid ratio for IgG. Cultures were maintained at 37 °C, 8% CO₂, and 125 rpm. At 18–22 h post-transfection, glucose (4 g/L) and valproic acid (3 mM) were added. Supernatants were harvested after 4–7 days.

Antibodies by Protein G affinity chromatography (HiTrap Protein G HP, Cytiva; phosphate equilibration at pH 7.0, glycine elution at pH 2.7, immediate Tris-HCl neutralization). RBDs were purified by immobilized metal affinity chromatography (HisTrap HP, Cytiva; phosphate/NaCl/imidazole buffer, pH 7.4; imidazole-gradient elution). Proteins were concentrated and exchanged into PBS using 10-kDa Amicon filters (Millipore). Purity was evaluated by 12% SDS-PAGE and antibody concentrations using the Quick Start Bradford Protein Assay (Bio-Rad).

#### Evaluation of antibody binding to SARS-CoV-2 RBD

Binding was assessed by indirect ELISA. MaxiSorp 96-well plates were coated overnight at 4°C with 50 µL/well RBD (2 µg/mL) in 50 mM carbonate buffer (pH 9.6), washed, and blocked for 1 h at room temperature with 5% milk in PBS/0.05% Tween-20. For screening, 50 µL transfected-cell supernatant was incubated for 30 min, followed by four PBST washes. Bound IgG was detected using HRP-conjugated anti-human IgG (1:10,000; Sigma-Aldrich), incubated for 30 min, and developed with TMB (ImmunoChemistry Technologies) for 20 min in the dark after washing. Reactions were stopped with H₂SO₄ and read at 450 nm. For quantitative binding, purified IgGs were tested against variant RBDs using twelve threefold serial dilutions starting at 5 µg/mL. EC₅₀ values were estimated from absorbance curves by four-parameter variable-slope nonlinear regression in GraphPad Prism 8.0.2.

## Aknowledgements

Computational resources were provided by the supercomputer system SHIROKANE at the Human Genome Center, Institute of Medical Science, the University of Tokyo.

This work was supported by Grants-in-Aid for Scientific Research from the Japan Society for the Promotion of Science [24K18097 to ML]. This study was supported (partly) by a Grant from the International Joint Usage/Research Center, the Institute of Medical Science, the University of Tokyo [K24-3124], and by a Grant from the Research Institute for Microbial Diseases, Osaka University [JRPRIMD25A2].

## Contributions

D.H.-T.: Conceptualization, Methodology, Data curation, Formal analysis, Visualization, Recombinant antibody production, Antibody binding evaluation, Writing – original draft, Writing – review and editing. M.L.: Conceptualization, Methodology, Formal analysis, Visualization, Writing – original draft, Writing – review and editing, Supervision, Funding acquisition. M.C.-C.: Recombinant antibody production. E.V.-H.: Antibody binding evaluation. D.M.S.: Funding acquisition, Writing – review and editing. K.N.: Funding acquisition, Writing – review and editing. J.H.: Conceptualization, Funding acquisition, Supervision, Writing – review and editing. All authors reviewed and approved the final manuscript.

## Main Figures and Tables legends

**Supplementary Figure 1.**
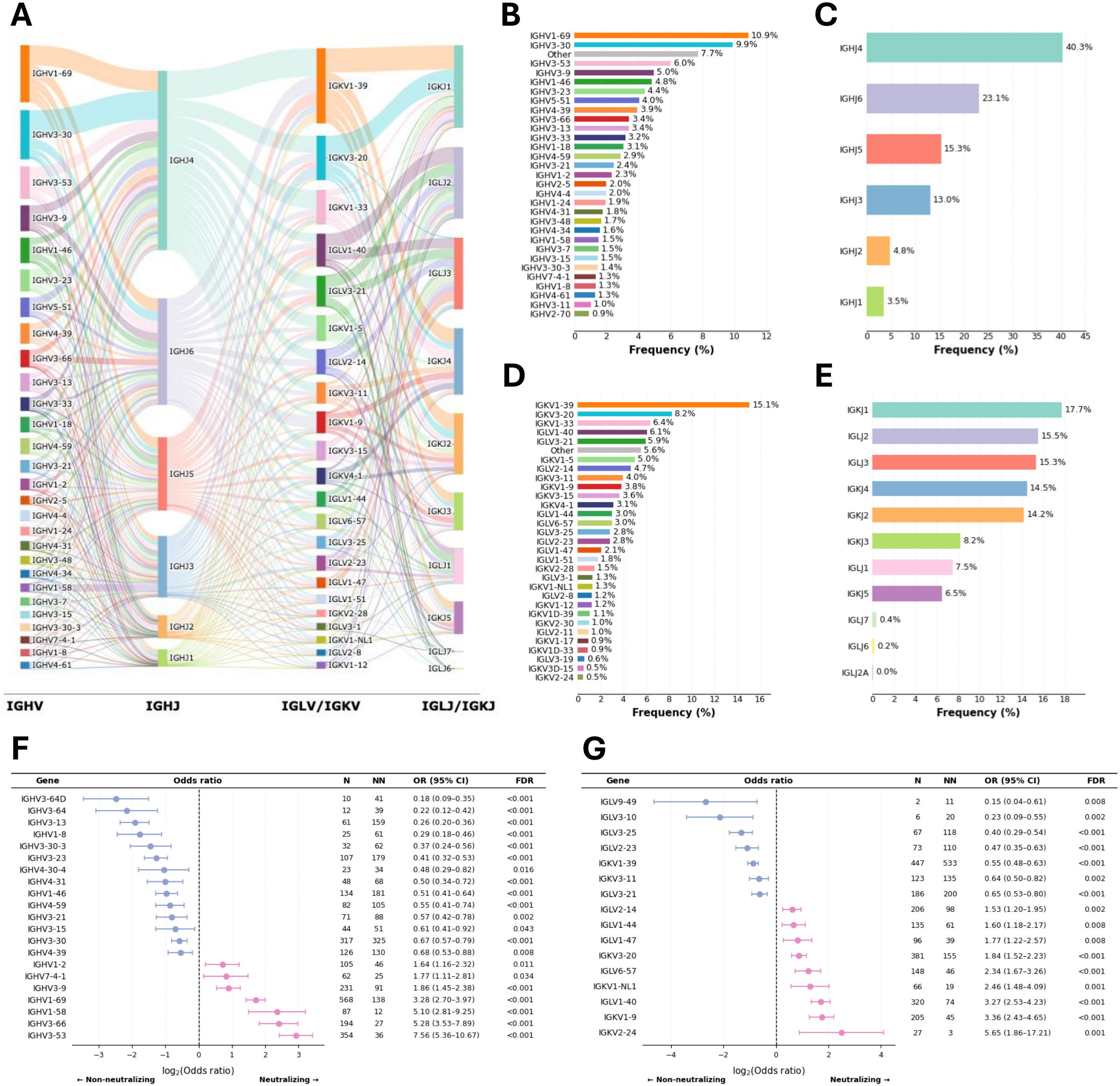
Germline gene usage and association with neutralization in the labeled antibody dataset. **(A)** Sankey diagram showing germline gene usage across heavy-chain V (IGHV), heavy-chain J (IGHJ), light-chain V (IGLV/IGKV), and light-chain J (IGLJ/IGKJ) genes. Link widths are proportional to the number of antibodies sharing each pair of consecutive gene annotations. For visualization, the 30 most frequent heavy- and light-chain V genes were retained, and antibodies assigned to the remaining V genes ( *Other*) were excluded from the Sankey diagram. **(B–E)** Distribution of germline gene usage across the complete antibody dataset for **(B)** IGHV, **(C)** IGHJ, **(D)** light-chain V (IGLV/IGKV), and **(E)** light-chain J (IGLJ/IGKJ) genes. Bars indicate the percentage of antibodies using each gene; low-frequency V genes are grouped as *Other* in panels B and D. **(F–G)** Forest plots showing V-gene associations with neutralization for **(F)** heavy-chain V genes and **(G)** light-chain V genes. Points represent odds ratios (ORs), and horizontal lines indicate 95% confidence intervals. ORs >1 indicate enrichment among neutralizing antibodies, whereas ORs <1 indicate enrichment among non-neutralizing antibodies. Pink and blue indicate associations with neutralizing and non-neutralizing antibodies, respectively. N and NN indicate the numbers of neutralizing and non-neutralizing antibodies carrying each gene. P values were calculated using Fisher’s exact test and adjusted for multiple comparisons using the Benjamini–Hochberg false discovery rate (FDR) procedure. Only associations remaining significant after FDR correction are shown.

**Supplementary Figure 2.**
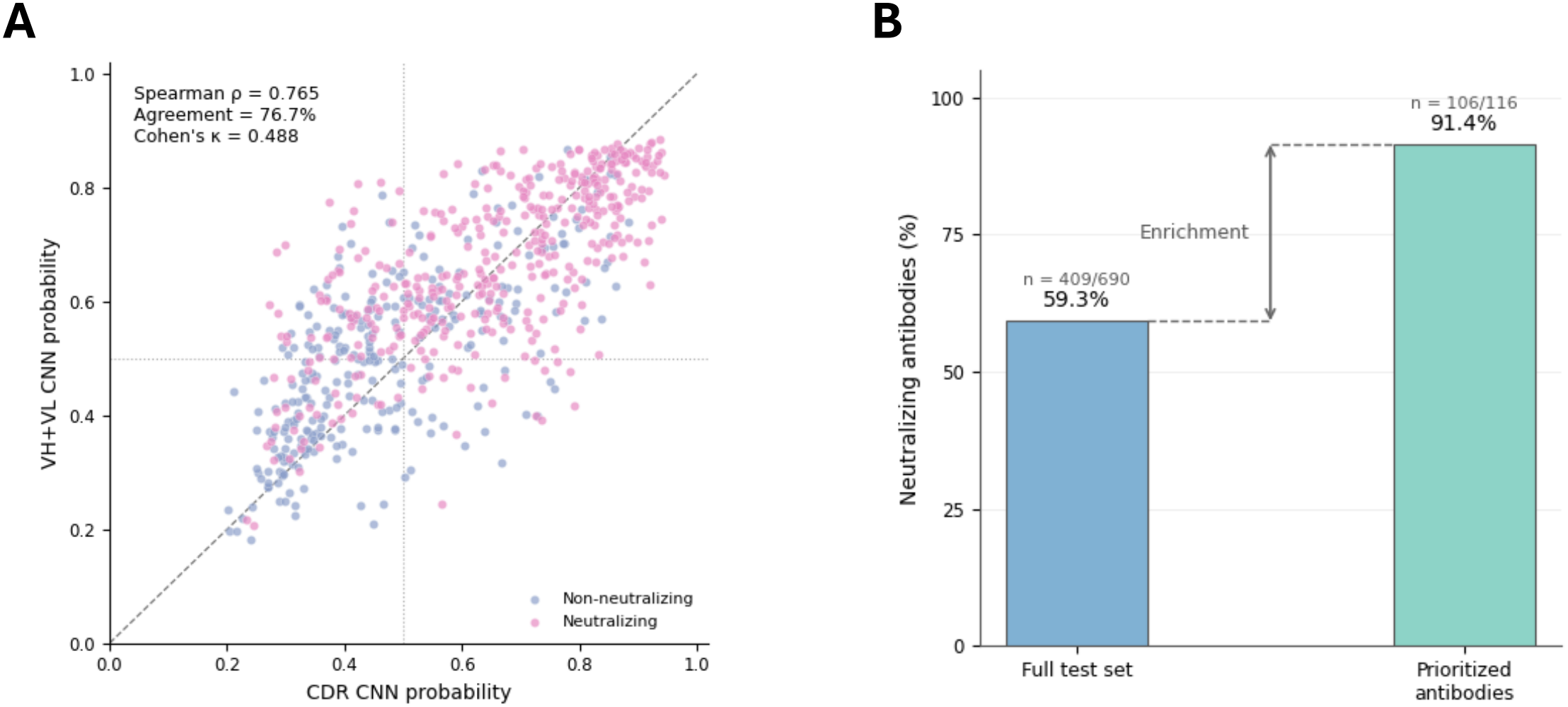
Comparison of CNN predictions and enrichment of neutralizing antibodies after computational prioritization. (A) Comparison of neutralization probabilities predicted by the CDR- and VH+VL-based AntiBERTy-CNN models for antibodies in the test set. Points are colored according to the experimentally assigned neutralization class. The dashed diagonal line indicates equal probabilities from both models, while dotted lines indicate the 0.5 classification threshold. Spearman’s correlation coefficient was used to assess the correspondence between the probability scores produced by the two CNN models, classification agreement quantified the proportion of antibodies assigned to the same binary class by both models, and Cohen’s κ measured agreement between their binary predictions while accounting for agreement expected by chance. (B) Proportion of experimentally neutralizing antibodies in the complete test set and among antibodies retained by the priority selection criteria. Values above the bars indicate the proportion and number of neutralizing antibodies relative to the total number of antibodies in each group. The increase in the proportion of neutralizing antibodies after prioritization is indicated as enrichment.

**Supplementary Figure 3.**
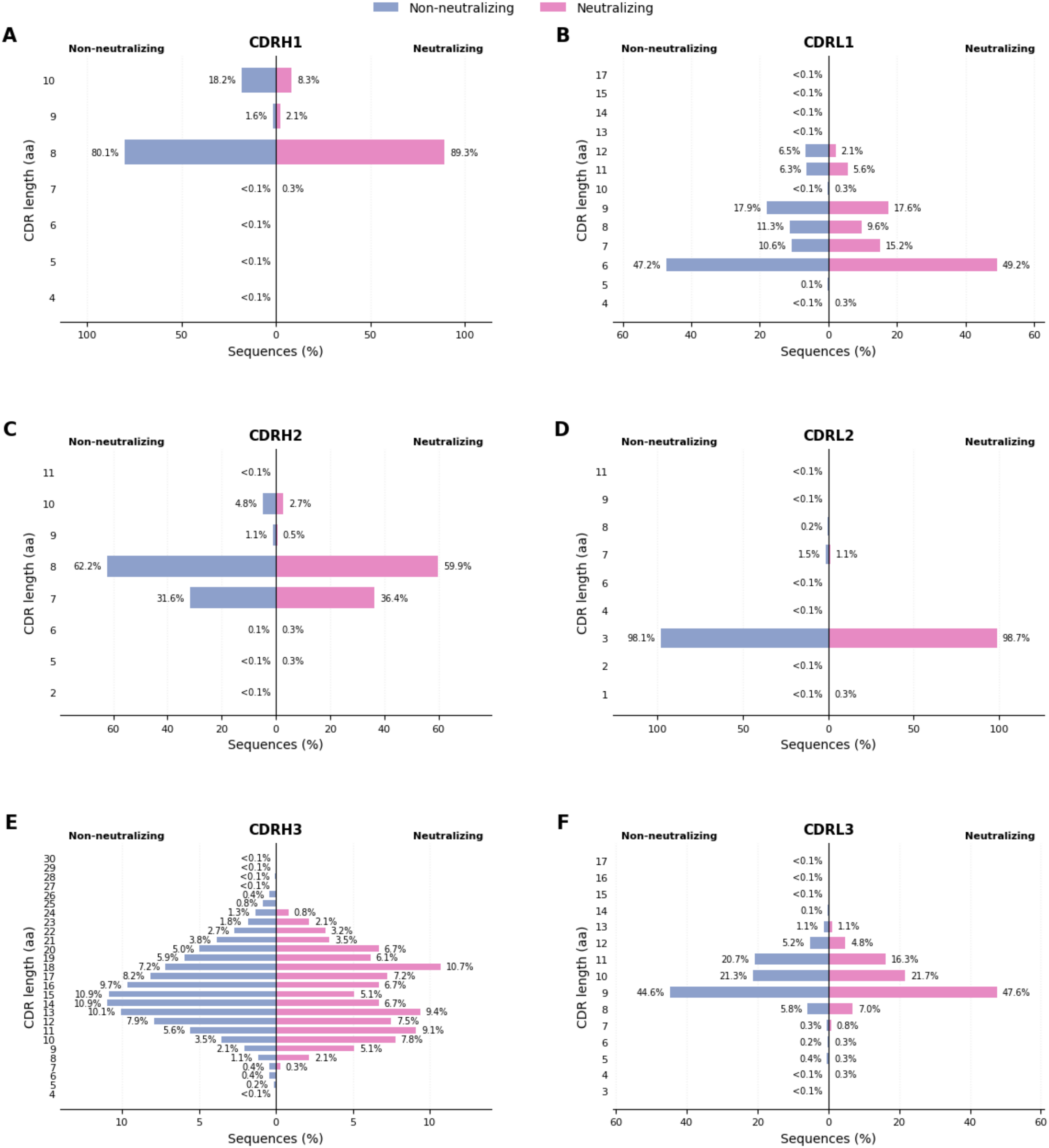
CDR length distributions in predicted neutralizing and non-neutralizing antibodies. Distribution of amino acid (aa) lengths for **(A)** CDRH1, **(B)** CDRL1, **(C)** CDRH2, **(D)** CDRL2, **(E)** CDRH3, and **(F)** CDRL3 in antibodies classified as neutralizing or non-neutralizing by the computational prioritization framework. Bars represent the percentage of sequences within each prediction group at each observed CDR length. Percentages were calculated independently within each group. Values below 0.1% are indicated as <0.1%.

**Supplementary Figure 4.**
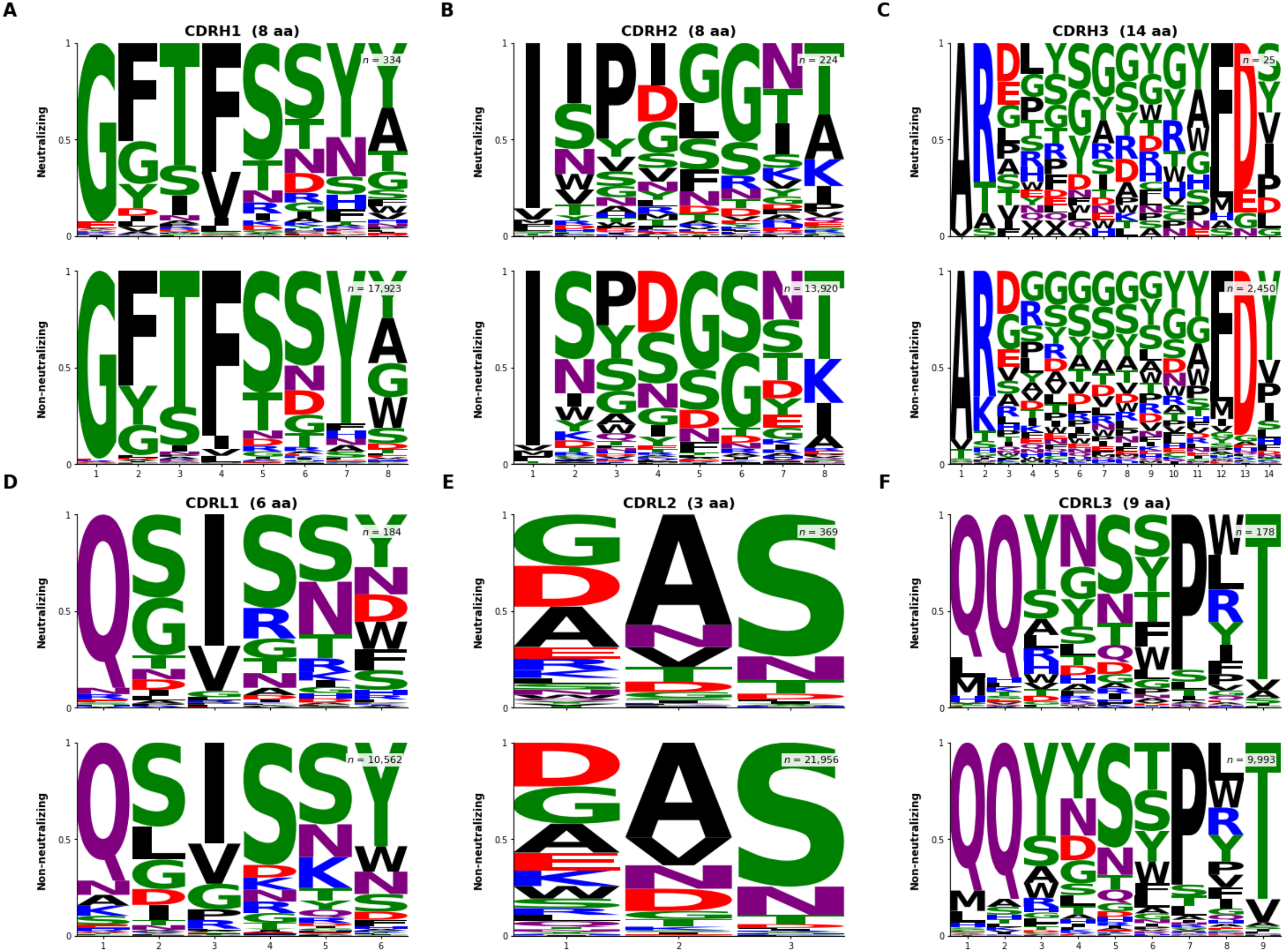
Amino acid sequence composition of CDRs in predicted neutralizing and non-neutralizing antibodies. Sequence logos showing amino acid frequencies across **(A)** CDRH1, **(B)** CDRH2, **(C)** CDRH3, **(D)** CDRL1, **(E)** CDRL2, and **(F)** CDRL3 in antibodies classified as neutralizing or non-neutralizing by the computational prioritization framework. For each CDR, the most frequently observed length in the complete analyzed repertoire was selected for visualization (CDRH1, 8 aa; CDRH2, 8 aa; CDRH3, 14 aa; CDRL1, 6 aa; CDRL2, 3 aa; and CDRL3, 9 aa). Sequence logos were generated separately for neutralizing and non-neutralizing antibodies without combining sequences of different lengths. Letter height represents the relative frequency of each amino acid at each position. The number of sequences included in each logo is indicated ( *n*).

**Supplementary Figure 5.**
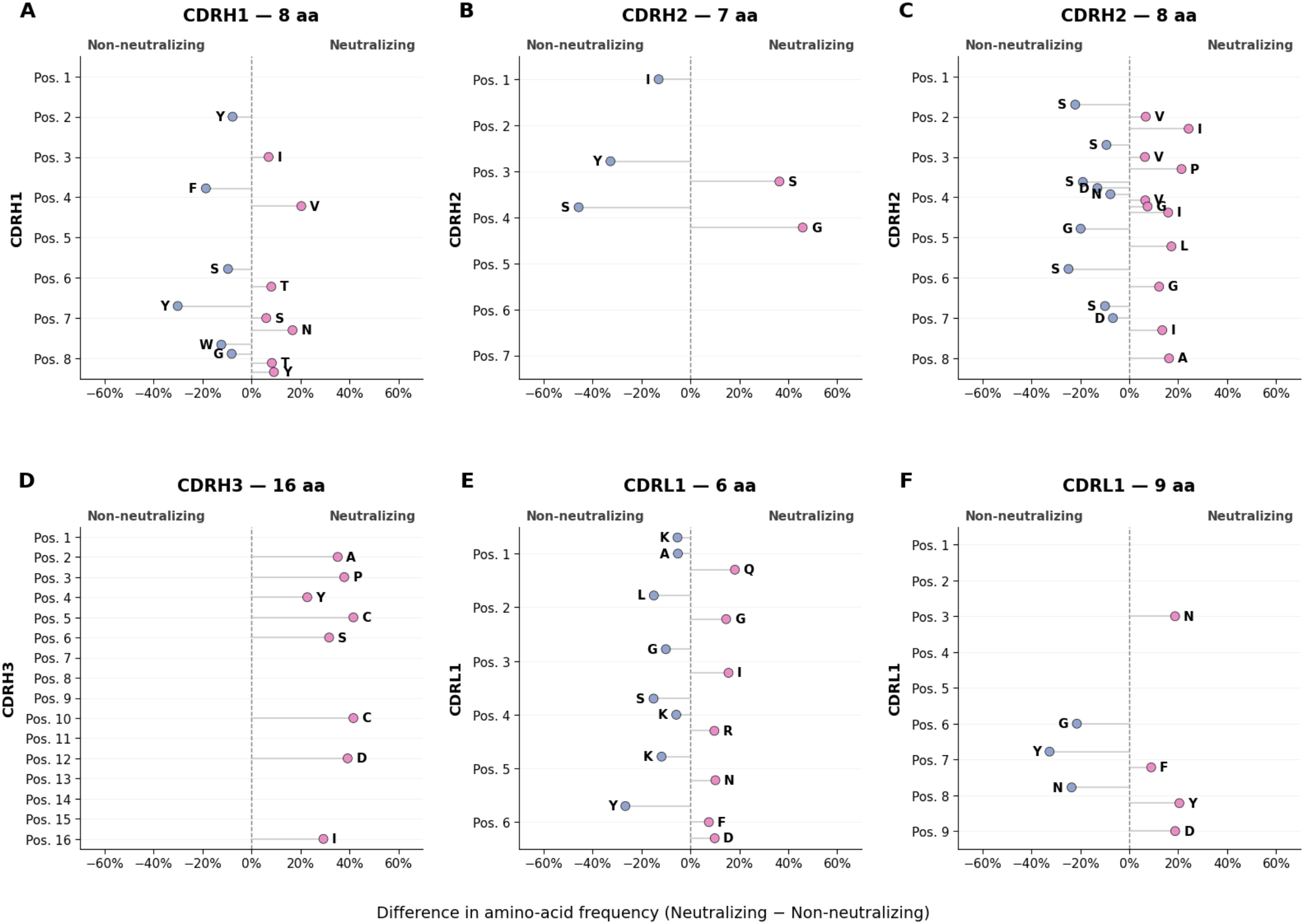
Position-specific differences in CDR amino acid usage between predicted neutralizing and non-neutralizing antibodies. Differential amino acid frequencies are shown for CDR-length strata containing at least five residue–position associations meeting both the statistical significance and effect-size criteria: **(A)** CDRH1, 8 aa; **(B)** CDRH2, 7 aa; **(C)** CDRH2, 8 aa; **(D)** CDRH3, 16 aa; **(E)** CDRL1, 6 aa; and **(F)** CDRL1, 9 aa. Each point represents an amino acid at a specific position, and horizontal lines indicate the difference in its frequency between the two prediction groups. Differences were calculated as the amino acid frequency in predicted neutralizing antibodies minus that in predicted non-neutralizing antibodies; therefore, positive values indicate higher frequency in the neutralizing group, whereas negative values indicate higher frequency in the non-neutralizing group. Residue-level differences were evaluated using two-sided Fisher’s exact tests with Benjamini–Hochberg correction for multiple comparisons. Only associations with FDR < 0.05 and an absolute frequency difference ≥5 percentage points are displayed. The criterion of at least five significant residue–position associations per CDR-length stratum was used only to select panels for visualization.

**Supplementary Figure 6.**
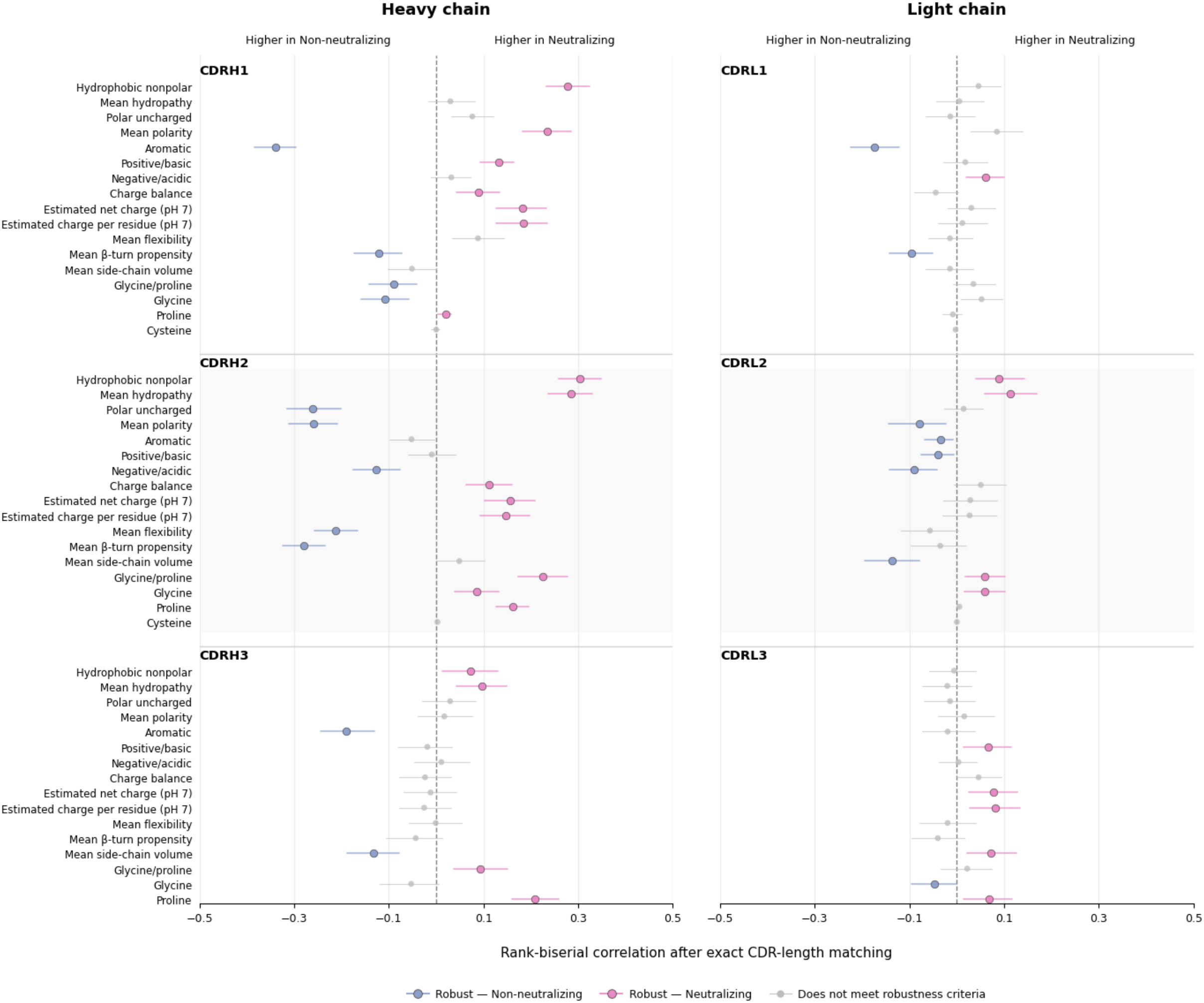
Physicochemical properties of CDRs associated with predicted antibody neutralization after controlling for CDR length. Physicochemical properties were compared between antibodies classified as neutralizing and non-neutralizing by the computational prioritization framework across heavy-chain (CDRH1, CDRH2, and CDRH3) and light-chain (CDRL1, CDRL2, and CDRL3) CDRs. Properties included residue-composition measures and sequence-derived descriptors of hydrophobicity, polarity, charge, flexibility, β-turn propensity, and side-chain volume. Differences in each property were initially evaluated using two-sided Mann–Whitney U tests, with Benjamini–Hochberg correction applied across all 102 CDR–property comparisons, and effect sizes were quantified using rank-biserial correlation. To control for differences in CDR-length distributions between prediction groups, all neutralizing antibodies were retained and non-neutralizing antibodies were randomly sampled within each exact CDR length to reproduce the neutralizing-group length distribution. This procedure was repeated 1,000 times. Points represent the median rank-biserial correlation across exact-length-matched iterations, and horizontal lines indicate the empirical 95% interval (2.5th–97.5th percentiles). Positive values indicate higher values in predicted neutralizing antibodies, whereas negative values indicate higher values in predicted non-neutralizing antibodies. Associations were considered robust when they were significant in the complete dataset after Benjamini–Hochberg correction (FDR < 0.05), retained the same effect direction in ≥95% of length-matched iterations, and their empirical 95% interval did not cross zero. Robust associations are shown in pink or blue according to the direction of the effect, whereas associations not meeting these robustness criteria are shown in gray.

**Supplementary Figure 7.**
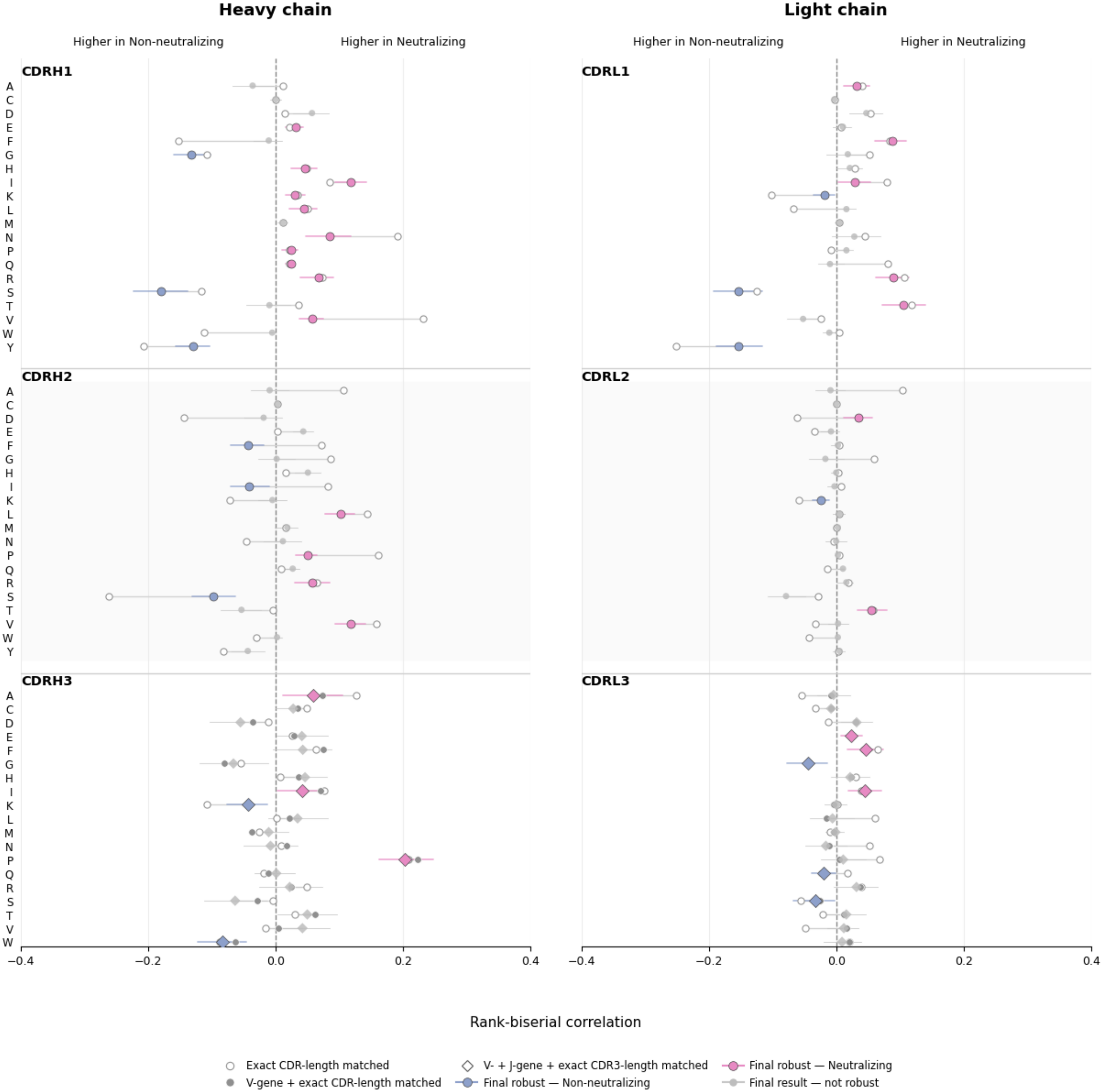
Amino acid composition differences after controlling for germline gene usage and CDR length. Global amino acid composition was compared between antibodies classified as neutralizing and non-neutralizing by the computational prioritization framework across heavy-chain (CDRH1, CDRH2, and CDRH3) and light-chain (CDRL1, CDRL2, and CDRL3) CDRs. For each antibody, the frequency of each amino acid was calculated across the complete sequence of the corresponding CDR, irrespective of residue position. Open circles indicate the median rank-biserial correlation obtained after matching for exact CDR length alone. For all CDRs, effects were subsequently estimated after simultaneous matching by V gene and exact CDR length. For CDRH3 and CDRL3, an additional matching step incorporating both V- and J-gene usage together with exact CDR3 length was performed to provide a more stringent control of germline-associated sequence variation. For CDRH1, CDRH2, CDRL1, and CDRL2, the V-gene- and length-matched estimate represents the final analysis, whereas for CDRH3 and CDRL3 it is shown as an intermediate estimate and the V+J+length-matched estimate represents the final analysis. Horizontal lines indicate the empirical 95% interval (2.5th–97.5th percentiles) of the final matched analysis. Positive rank-biserial correlations indicate higher amino acid frequencies in predicted neutralizing antibodies, whereas negative values indicate higher frequencies in predicted non-neutralizing antibodies. Final associations were considered robust when they were significant in the complete dataset after Benjamini–Hochberg correction (FDR < 0.05), retained the same effect direction in ≥95% of the corresponding matched iterations, and their empirical 95% interval did not cross zero. Final robust associations are shown in pink or blue according to the direction of the effect, whereas final associations not meeting these robustness criteria are shown in gray. Connecting lines illustrate changes in effect size as progressively stricter matching criteria were applied. Open circles indicate exact CDR-length-matched estimates, gray filled circles indicate V-gene- and exact-length-matched estimates, and diamonds indicate V- and J-gene- and exact-length-matched estimates for CDRH3 and CDRL3.

**Suplemmentary Table 1.** Sequence and binding differences among closely related antibodies. Sequence characteristics and binding EC₅₀ values are shown for selected computationally prioritized antibodies. The upper comparison includes six closely related antibodies sharing the same heavy- and light-chain germline gene assignments (IGHV1-58/IGHJ3 and IGKV3-20/IGKJ1). Despite their high sequence similarity, particularly in the light-chain CDRs, only mAb22562 showed quantifiable binding to BA.2 RBD within the tested concentration range. The lower comparison shows mAb16643 and mAb16644, which share the same heavy-chain germline gene assignments and identical heavy-chain CDR sequences but differ in light-chain gene usage and CDR sequences. Binding EC₅₀ values against WT and BA.2 RBD are shown in µg/mL; values above the tested concentration range are indicated as >5. Within each comparison, variable CDR residues are highlighted in bold red.

| **Closely related antibodies** |  |  |  |  |  |  |  |  |  |  |  |  |
|  | **Heavy chain** |  |  |  |  | **Light chain** |  |  |  |  | **EC<sub>50</sub> (µg/mL)** |  |
|  | **IGHV** | **IGHJ** | **CDRH1** | **CDRH2** | **CDRH3** | **IGKV** | **IGKJ** | **CDRL1** | **CDRL2** | **CDRL3** | **WT** | **BA.2** |
|---|---|---|---|---|---|---|---|---|---|---|---|---|
| mAb 22557 | IGHV1-58 | IGHJ3 | GFTF**TT**SA | IV**V**GSG**N**T | AA**PY**C**SSTS**C**S**D**A**FD**I** | IGKV3-20 | IGKJ1 | QSV**S**SSY | G**P**S | QQYG**S**SPWT | 0.022 | >5 |
| mAb 22558 | IGHV1-58 | IGHJ3 | GFTF**SN**SA | IV**V**GSG**K**T | AA**NS**C**SGST**C**Y**D**A**FD**I** | IGKV3-20 | IGKJ1 | QSV**S**SSY | G**A**S | QQYG**S**SPWT | 0.057 | >5 |
| mAb 22559 | IGHV1-58 | IGHJ3 | GFTF**TS**SA | IV**V**GSG**N**T | AA**PF**C**SSTT**C**Q**D**A**FD**I** | IGKV3-20 | IGKJ1 | QSV**S**SSY | G**A**S | QQYG**N**SPWT | 0.17 | >5 |
| mAb 22560 | IGHV1-58 | IGHJ3 | GFTF**YS**SA | IV**I**GSG**N**T | AA**PY**C**SRTT**C**R**D**G**FD**I** | IGKV3-20 | IGKJ1 | QSV**S**SSY | G**A**S | QQYG**S**SPWT | 0.063 | >5 |
| mAb 22561 | IGHV1-58 | IGHJ3 | GFTF**SS**SA | IV**V**GSG**N**T | AA**PH**C**NRST**C**Y**D**G**FD**L** | IGKV3-20 | IGKJ1 | QSV**S**SSY | G**A**S | QQYG**S**SPWT | 0.027 | >5 |
| mAb 22562 | IGHV1-58 | IGHJ3 | GFTF**TT**SA | IV**V**GSG**N**T | AA**PY**C**NTTS**C**R**D**G**FD**I** | IGKV3-20 | IGKJ1 | QSV**R**SSY | G**A**S | QQYG**T**SPWT | 0.034 | 0.61 |
| **Identical heavy-chain CDRs with distinct light-chain gene usage** |  |  |  |  |  |  |  |  |  |  |  |  |
|  | **Heavy chain** |  |  |  |  | **Light chain** |  |  |  |  | **EC<sub>50</sub> (µg/mL)** |  |
|  | **IGHV** | **IGHJ** | **CDRH1** | **CDRH2** | **CDRH3** | **IGKV** | **IGKJ** | **CDRL1** | **CDRL2** | **CDRL3** | **WT** | **BA.2** |
| mAb 16643 | IGHV3-53 | IGHJ4 | GFTVSGNY | IYSGGST | ARAFSTSSEF | IGKV1-5 | IGKJ2 | QS**I**SS**W** | **K**AS | **H**Q**YNSYS**T | >5 | >5 |
| mAb 16644 | IGHV3-53 | IGHJ4 | GFTVSGNY | IYSGGST | ARAFSTSSEF | IGKV3-11 | IGKJ5 | QS**V**SS**Y** | **D**AS | **Q**Q**RSNWP**T | 1.34 | 2.67 |

## Bibliography

1. Horns, F., Dekker, C.L. and Quake, S.R. (2020) Memory B Cell Activation, Broad Anti-influenza Antibodies, and Bystander Activation Revealed by Single-Cell Transcriptomics. Cell Reports, 30, 905–913.e6.

2. Setliff, I., Shiakolas, A.R., Pilewski, K.A., et al. (2019) High-Throughput Mapping of B Cell Receptor Sequences to Antigen Specificity. Cell, 179, 1636–1646.e15.

3. Khoury, D.S., Wheatley, A.K., Ramuta, M.D., et al. (2020) Measuring immunity to SARS-CoV-2 infection: comparing assays and animal models. Nat Rev Immunol, 20, 727–738.

4. Mason, D.M., Friedensohn, S., Weber, C.R., et al. (2021) Optimization of therapeutic antibodies by predicting antigen specificity from antibody sequence via deep learning. Nat Biomed Eng, 5, 600–612.

5. Akbar, R., Bashour, H., Rawat, P., et al. (2022) Progress and challenges for the machine learning-based design of fit-for-purpose monoclonal antibodies. mAbs, 14, 2008790.

6. Pantaleo, G., Correia, B., Fenwick, C., et al. (2022) Antibodies to combat viral infections: development strategies and progress. Nat Rev Drug Discov, 21, 676–696.

7. Murin, C.D., Wilson, I.A. and Ward, A.B. (2019) Antibody responses to viral infections: a structural perspective across three different enveloped viruses. Nat Microbiol, 4, 734–747.

8. Shrock, E.L., Timms, R.T., Kula, T., et al. (2023) Germline-encoded amino acid– binding motifs drive immunodominant public antibody responses. Science, 380, eadc9498.

9. Abu-Shmais, A.A., Vukovich, M.J., Wasdin, P.T., et al. (2024) Antibody sequence determinants of viral antigen specificity. mBio, 15, e01560–24.

10. Rao, V.N. and Coelho, C.H. (2025) Public antibodies: convergent signatures in human humoral immunity against pathogens. mBio, 16, e02247–24.

11. Kuroda, D., Shirai, H., Jacobson, M.P., et al. (2012) Computer-aided antibody design. Protein Eng Des Sel, 25, 507–522.

12. Setliff, I., McDonnell, W.J., Raju, N., et al. (2018) Multi-Donor Longitudinal Antibody Repertoire Sequencing Reveals the Existence of Public Antibody Clonotypes in HIV-1 Infection. Cell Host & Microbe, 23, 845–854.e6.

13. Natsrita, P., Charoenkwan, P., Shoombuatong, W., et al. (2024) Machine-learning-assisted high-throughput identification of potent and stable neutralizing antibodies against all four dengue virus serotypes. Sci Rep, 14, 17165.

14. Dănăilă, V.-R., Avram, S. and Buiu, C. (2022) The applications of machine learning in HIV neutralizing antibodies research—A systematic review. Artificial Intelligence in Medicine, 134, 102429.

15. Liu, Y., Nie, Z., Chen, J., et al. (2026) Antibody–antigen neutralization prediction by integrating structural information distillation and physicochemical constraints. Briefings in Bioinformatics, 27, bbag165.

16. Zhang, J., Du, Y., Zhou, P., et al. (2022) Predicting unseen antibodies’ neutralizability via adaptive graph neural networks. Nat Mach Intell, 4, 964– 976.

17. Rives, A., Meier, J., Sercu, T., et al. (2021) Biological structure and function emerge from scaling unsupervised learning to 250 million protein sequences. Proceedings of the National Academy of Sciences, 118, e2016239118.

18. Elnaggar, A., Heinzinger, M., Dallago, C., et al. (2022) ProtTrans: Toward Understanding the Language of Life Through Self-Supervised Learning. IEEE Transactions on Pattern Analysis and Machine Intelligence, 44, 7112–7127.

19. Brandes, N., Ofer, D., Peleg, Y., et al. (2022) ProteinBERT: a universal deep-learning model of protein sequence and function. Bioinformatics, 38, 2102–2110.

20. Ruffolo, J.A., Gray, J.J. and Sulam, J. (2021) Deciphering antibody affinity maturation with language models and weakly supervised learning. 10.48550/arXiv.2112.07782.

21. Leem, J., Mitchell, L.S., Farmery, J.H.R., et al. (2022) Deciphering the language of antibodies using self-supervised learning. Patterns, 3, 100513.

22. Olsen, T.H., Moal, I.H. and Deane, C.M. (2022) AbLang: an antibody language model for completing antibody sequences. Bioinformatics Advances, 2.

23. Raybould, M.I.J., Kovaltsuk, A., Marks, C., et al. (2021) CoV-AbDab: the coronavirus antibody database. Bioinformatics, 37, 734–735.

24. Cao, Y., Jian, F., Wang, J., et al. (2023) Imprinted SARS-CoV-2 humoral immunity induces convergent Omicron RBD evolution. Nature, 614, 521–529.

25. García-Vega, M., Llamas-Covarrubias, M.A., Loza, M., et al. (2024) Single-cell transcriptomic analysis of B cells reveals new insights into atypical memory B cells in COVID-19. Journal of Medical Virology, 96, e29851.

26. Sela-Culang, I., Kunik, V. and Ofran, Y. (2013) The Structural Basis of Antibody-Antigen Recognition. Front Immunol, 4, 302.

27. Fernández-Quintero, M.L., Georges, G., Varga, J.M., et al. Ensembles in solution as a new paradigm for antibody structure prediction and design. MAbs, 13, 1923122.

28. Kunik, V., Peters, B. and Ofran, Y. (2012) Structural consensus among antibodies defines the antigen binding site. PLoS Computational Biology, 8, e1002388.

29. Andreano, E., Nicastri, E., Paciello, I., et al. (2021) Extremely potent human monoclonal antibodies from COVID-19 convalescent patients. Cell, 184, 1821–1835.e16.

30. Wang, Y., Yuan, M., Lv, H., et al. (2022) A large-scale systematic survey reveals recurring molecular features of public antibody responses to SARS-CoV-2. Immunity, 55, 1105–1117.e4.

31. Pushparaj, P., Nicoletto, A., Sheward, D.J., et al. (2023) Immunoglobulin germline gene polymorphisms influence the function of SARS-CoV-2 neutralizing antibodies. Immunity, 56, 193–206.e7.

32. Tan, T.J.C., Yuan, M., Kuzelka, K., et al. (2021) Sequence signatures of two public antibody clonotypes that bind SARS-CoV-2 receptor binding domain. Nat Commun, 12, 3815.

33. Wu, N.C., Yuan, M., Liu, H., et al. (2020) An Alternative Binding Mode of IGHV3-53 Antibodies to the SARS-CoV-2 Receptor Binding Domain. Cell Reports, 33, 108274.

34. Olsen, T.H., Moal, I.H. and Deane, C.M. (2024) Addressing the antibody germline bias and its effect on language models for improved antibody design. Bioinformatics, 40, btae618.

35. Li, L., Chen, S., Miao, Z., et al. (2019) AbRSA: A robust tool for antibody numbering. Protein Science, 28, 1524–1531.

36. Wolf, T., Debut, L., Sanh, V., et al. (2020) Transformers: State-of-the-Art Natural Language Processing. In Proceedings of the 2020 Conference on Empirical Methods in Natural Language Processing: System Demonstrations. Association for Computational Linguistics, Online, pp. 38–45.

37. Chen, T. and Guestrin, C. (2016) Xgboost: A scalable tree boosting system. In Proceedings of the 22nd acm sigkdd international conference on knowledge discovery and data mining. pp. 785–794.

38. Cortes, C. and Vapnik, V. (1995) Support-vector networks. Machine learning, 20, 273–297.

39. Breiman, L. (2001) Random forests. Machine learning, 45, 5–32.

40. Cover, T. and Hart, P. (1967) Nearest neighbor pattern classification. IEEE transactions on information theory, 13, 21–27.

41. Pedregosa, F., Varoquaux, G., Gramfort, A., et al. (2018) Scikit-learn: Machine Learning in Python. 10.48550/arXiv.1201.0490.

42. Lemaitre, G., Nogueira, F. and Aridas, C.K. (2016) Imbalanced-learn: A Python Toolbox to Tackle the Curse of Imbalanced Datasets in Machine Learning. 10.48550/arXiv.1609.06570.

43. McInnes, L., Healy, J. and Melville, J. (2018) Umap: Uniform manifold approximation and projection for dimension reduction. arXiv preprint arXiv:1802.03426.

44. Davies, D.L. and Bouldin, D.W. (1979) A cluster separation measure. IEEE Trans Pattern Anal Mach Intell, 1, 224–227.

45. Caliński, T. and Harabasz, J. (1974) A dendrite method for cluster analysis. Communications in Statistics, 3, 1–27.

46. Rousseeuw, P.J. (1987) Silhouettes: A graphical aid to the interpretation and validation of cluster analysis. Journal of Computational and Applied Mathematics, 20, 53–65.

47. Šošić, M. and Šikić, M. (2017) Edlib: a C/C++ library for fast, exact sequence alignment using edit distance. Bioinformatics, 33, 1394–1395.

48. Cock, P.J., Antao, T., Chang, J.T., et al. (2009) Biopython: freely available Python tools for computational molecular biology and bioinformatics. Bioinformatics, 25, 1422.

49. Andreano, E., Paciello, I., Marchese, S., et al. (2022) Anatomy of Omicron BA.1 and BA.2 neutralizing antibodies in COVID-19 mRNA vaccinees. Nat Commun, 13, 3375.

50. Liu, H., Kaku, C.I., Song, G., et al. (2022) Human antibodies to SARS-CoV-2 with a recurring YYDRxG motif retain binding and neutralization to variants of concern including Omicron. Commun Biol, 5, 766.

51. Van Rossum, G., Drake, F.L., and others (1995) Python reference manual Centrum voor Wiskunde en Informatica, Amsterdam.

52. Hunter, J.D. (2007) Matplotlib: A 2D graphics environment. Computing in science & engineering, 9, 90–95.

53. Klausberger, M., Kienzl, N.F., Stadlmayr, G., et al. (2022) Designed SARS-CoV-2 receptor binding domain variants form stable monomers. Biotechnology Journal, 17.

54. Lu, Y., Ao, D., He, X., et al. (2024) The rising SARS-CoV-2 JN.1 variant: evolution, infectivity, immune escape, and response strategies. MedComm, 5.

